# Accordion Cloning Enables Rational Antibody Design Using Defined DNA Libraries

**DOI:** 10.64898/2026.12.01.770663

**Authors:** Shane J. Caldwell, Desiree Lim, Susie Miki Harris, Christopher Wei, Amy Pandya-Jones, Gary Tong, Aarti Balasubramani, Serina Li, Shunsuke Takenaka, Austin Rice, Robert Vernon, Kevin Graham, Peng Li, Santino Valiulis, Suzanne Edavettal, Ai Ching Lim, Christine E. Tinberg, Marissa Mock, Sarah J. Van Driesche

**Affiliations:** Amgen

**Author notes:** These authors contributed equally to the work (Shane J. Caldwell, Desiree Lim).

## Abstract

Advances in computational antibody design are outpacing innovations in the affordable construction of defined DNA libraries, with commercial DNA libraries constrained by degeneracy, length, and cost. The size and pairing requirements of the two variable domains in monoclonal antibodies challenge defined library construction. We present Accordion Cloning for assembly of defined libraries of a parent antibody with paired VH:VL variable domains and all CDR residues designable. We demonstrate construction of a noncombinatorial 12,000 variant library from a 500 nt gene pool without indirect pairing or shuffling of VH:VL sequences. Of 380 designs prioritized by yeast display, 180 delivered favorable manufacturability profiles including designs with improvement in affinity up to one order of magnitude relative to parent. Of a subset formulated at high concentration, half showed a 30-46% reduction in viscosity. These findings demonstrate the enabling capability of Accordion Cloning in unlocking paired VH:VL designs that deliver enhanced manufacturability profiles.

**Definitions:** mAb: monoclonal antibody; VH: variable domain of the antibody heavy chain; VL: variable domain of the antibody light chain; CDR: complementarity-determining region; Fv: variable fragment of a mAb (VH or VL); Fab: fragment antigen binding, (VH + VL); Fc: fragment crystallizable, the non-variable portion of a mAb; nt: nucleotide; aa: amino acid; NGS: Next-generation sequencing

## Introduction

Modern methods in physics- and machine learning-based protein design are revolutionizing antibody development. From a parental sequence or structure, these methods can sample sequence space and suggest variants that aim to optimize measures of antibody fitness such as binding affinity, specificity, immunogenicity, yield, aggregation propensity, and solution viscosity, among other features. These design methods can suggest combinations of amino acids that are located distally in linear sequence, including across chains ^1^. Using protein structure and function inputs, they can explore a more aggressive combination of sequence changes than established library sampling methods like site saturation mutagenesis or combinatorial shuffling without compromising fitness^2^. Efficiently producing libraries of such designs necessitates encoding sequence changes within fully defined (noncombinatorial, nondegenerate) libraries that capture both chains (**Fig. 1a**). Current commercial DNA library offerings cannot effectively meet this need because they are either combinatorial, degenerate, too short, or too expensive for routine use. This technical gap in the affordable generation of long, defined DNA libraries is a significant constraint on the design-test-build cycle for computationally driven antibody engineering.

**Figure 1:**
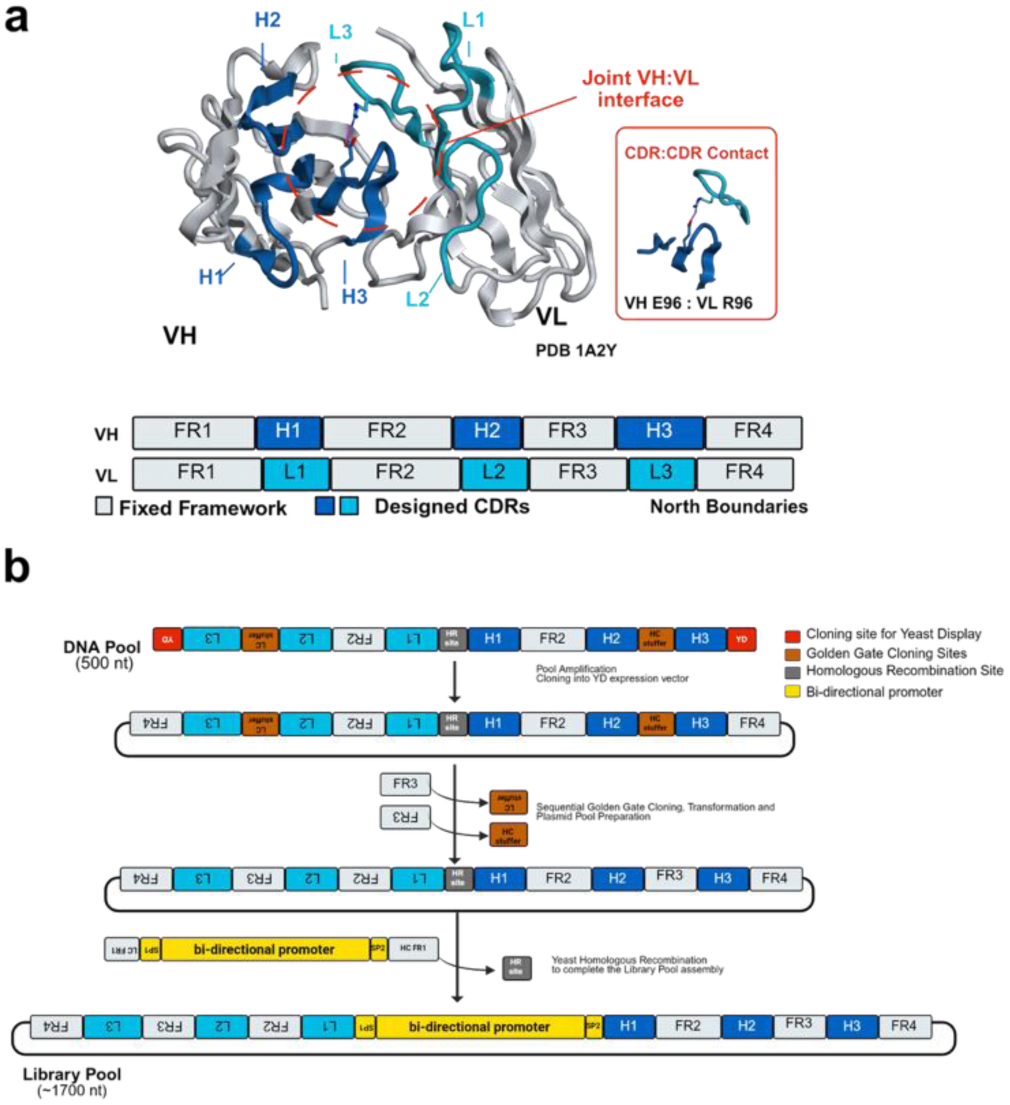
Accordion Cloning permits intentional exploration of the full VH:VL CDR sequence space, capturing defined combinations of mutations across two chains. **(a) The complementarity-determining regions (CDRs) of an antibody Fv are structurally coupled, but distant in primary sequence space**. PDB 1A2Y is used for illustrative purposes. The major binding residues of functional importance in an antibody are spread across 6 loops on both heavy and light chains. These residues can form specific and coupled contact across the VH:VL interface (example E96:R96 salt bridge; inset), even though they may be encoded by distant regions of the VH and VL genes. (b) Schematic overview of Accordion Cloning. A 500 nt commercial gene pool is expanded into a 1700 nt final Fab yeast display library while preserving predefined VH:VL pairings. Each starting sequence encodes one predefined VH:VL pair, with VH in forward orientation and VL in reverse orientation, and contains all six CDRs, the Framework 2 sequences, stuffers, and flanking sequences required for assembly. PCR extends the terminal Framework 4 sequences and adds cloning sites for insertion into a yeast display vector. Golden Gate assembly then sequentially introduces the VH and VL Framework 3 sequences, maintaining the physical linkage of each VH:VL pair. Homologous recombination in yeast then adds a central fragment containing a bidirectional promoter, two signal peptide sequences, and the remaining VH and VL Framework 1 sequences.

Construction of defined variant libraries is tractable for small protein domains such as single-domain antibodies ^3^ and *de novo* proteins ^4^, in which the entire sequence can be encoded in a single DNA pool under 500 nt in length. However, full sampling of desired sequence changes across the complementarity-determining regions (CDRs) of a single mAb often requires modification of six separate regions across two protein chains **(Fig. 1a).** To fully realize the power of modern design methodologies, heavy and light chain variable regions should be designed as a single coherent functional unit that jointly dictates antigen binding, and that requires specified VH:VL pairings and not random or combinatorial assortment. Due to constraints of commercial DNA libraries, successful examples of methods to construct defined mAb libraries have been limited to cases where only one chain was designed ^5^, where independently synthesized VH and VL libraries were annealed using barcodes ^6^, or where oligo stitching was used to generate a small (325-member) pool of mAbs ^7^.

This work presents Accordion Cloning, a method to create defined mAb libraries of specific VH:VL pairs without reliance on indirect association strategies. Named for its ability to expand the length of a starting DNA pool several fold while maintaining physical linkage of sequences, Accordion Cloning supports deliberate design of specified VH:VL pairings at scale. It avoids combinatorial reassortment and explicitly captures epistatic relationships between residues that are distant in sequence space but proximal in structure space. Cloning can be completed in under one week, accelerating the design and rescue of therapeutic antibodies. The method is extensible to other protein engineering contexts where noncontiguous variable regions are designed simultaneously, such as antibodies with variable-length loops, repeat-architecture proteins, and enzymes ^8^.

In this study, we demonstrate the utility of Accordion cloning on an antibody diversification task. Twelve thousand alternate variants of a candidate mAb were constructed with Accordion Cloning and screened for retained or improved affinity for the target antigen along with improved developability profiles. Construction of the full-length (1700 nt) DNA library from a 500 nt starting gene pool was highly efficient with 98% of designed variants detected in the final library. Yeast display was used to stratify the variants based on binding relative to the parental clone. At a ligand concentration near the parental K_D_, 17.5% of designs were enriched, compared with 5% under more stringent selection using a 10-fold lower ligand concentration. Selection of 380 top candidates for clonal biophysical characterization identified 180 with promising developability profiles and up to a full order of magnitude improvement in affinity relative to parent. Formulation of 21 candidates at high concentration found half (10/21) had at least 30% reduced viscosity compared to parent (up to 46% reduction) and all 21 retained functional activity equivalent to parent. Together, these results demonstrate that Accordion Cloning delivers large, high-quality DNA libraries of defined VH:VL pairs at low cost per sequence, enabling efficient discovery of enhanced variants of a clinical mAb at pipeline-relevant speed.

## Results

### Computational Design Strategy

To test the feasibility of Accordion Cloning in generating defined libraries, a mAb of clinical interest was used. Starting from an Amgen proprietary crystal structure of the Fab fragment in complex with its intended target, two design approaches to generate far-from-parent sequence variants that retain antigen binding were deployed in parallel. First, RosettaAntibodyDesign ^9^ was used to generate 48,000 alternate structures with modified sequences. Second, proteinMPNN ^10^ was used to generate 300,000 sequences; 100,000 using the original proteinMPNN weights and 200,000 with AbMPNN weights ^11^. Designs were then selected with a bias toward high log-likelihood of VH:VL pairs using the AbLang model ^12^. A local pick-and-remove algorithm was used to ensure diversity in the selected designs. The final designed library contained 1 to 22 (median 6) mutations per sequence, impacting 56 out of 64 CDR designable residues using structurally-conserved boundaries ^13^, a number intractable to explore through degenerate or combinatoric approaches. Sequences that would have introduced novel N-linked glycosylation sites or cysteine residues were excluded. Beyond this constraint, models were not directly optimized toward improved developability. Instead, diversification alone was used with the hypothesis that sampling productive sequence space at a distance from the parent could escape local minima in molecular properties.

The experimental pool of antibodies selected for yeast display validation consisted of i) 9960 unique protein designs, ii) alternate-codon nucleotide variants of 2000 of those sequences, and iii) 40 alternate-codon variants of the parent molecule to serve as internal positive controls. CDR sequences were independently codon optimized using DNAChisel ^14^ to facilitate commercial gene pool synthesis and accurate reference mapping for long-read sequencing.

### Accordion Cloning workflow and DNA library evaluation

In this study, yeast surface display was applied to the designed variants to assess variant impact. To generate the library, the VH and VL sequences were expressed from a bidirectional promoter, with the assembled Fab displayed on the yeast surface through a C-terminal α-agglutinin fusion to the Fd fragment. Commercial DNA library options are typically limited to 500 nt or less which permits encoding of a single VH or VL domain but is insufficient to encode a complete VH:VL pair. Thus, to maximize the designable space on the Fv fragment while meeting the length constraint of the commercial gene pool, a DNA pool architecture was designed that contained all six CDRs with minimal framework regions. Cloning stuffers and primer toeholds were designed to permit later addition of fixed-sequence frameworks. Importantly, frameworks were inserted into the library sequentially, so that the topology of the pool was maintained and physical linkage between specific VH and VLs was never broken.

This Accordion Cloning method is illustrated in **Fig. 1b**. First, the 500 nt commercial gene pool was amplified by PCR to add Framework 4 sequences and terminal Golden Gate cloning sites, followed by insertion into a vector backbone. Next, two additional rounds of Golden Gate were sequentially performed to introduce HC and LC Framework 3 sequences. Finally, the plasmid pool was linearized and co-transformed into yeast with a cassette containing HC and LC Framework 1 sequences and the bidirectional promoter. Homologous recombination in yeast generated the final library product.

Next-generation sequencing (NGS) was applied after each cloning and yeast display step to monitor fidelity of library composition, evenness of sequence representation, carry-through of unmodified inputs from preceding cloning steps, and generation of unwanted chimeric assemblies. Upon demonstrating equivalent performance in reference calling, long read sequencing was prioritized over short-read approaches (see Methods). The yeast display-positive library maintained 98% of the originally designed 12,000 DNA-encoded sequences, with 84% of final sequences within 1 log of the median sequence enrichment value, indicating uniform library coverage (**Supplemental Fig. 1**). The quality of the library was additionally assessed through mapping analysis which showed that 90.1% of Nanopore reads in the yeast display-positive library met a 90% reference coverage threshold and of these reads, 99.3% matched an intended reference, indicating absence of chimeric products (**Supplemental Table 1**). To accommodate the inherent base-calling limitations of Nanopore sequencing, the accuracy threshold was set at 90%, permitting mapping to VH or VL references with high confidence due to use of codon optimization to differentiate similar protein sequences at the DNA level. While it is expected that synthesis errors present in the original commercial gene pools would be carried through to the final library, clonally validated designs were sequence-confirmed. Together, these results demonstrate that Accordion Cloning can produce a functional surface-display library with near-complete representation of the designed variants and high fidelity in both library architecture and sequence. Importantly, the absence of chimeric products indicated success in maintaining the intended VH:VL linkages throughout the cloning process.

### Screening and Prioritization of the 12K library

To determine if the design approach delivered meaningful improvements in antibody function, the library was subjected to an antigen screening campaign by display. To this end, the library was transformed into *Saccharomyces cerevisiae* with a transformed library size of 6.18 x 10^6^, covering theoretical diversity of the DNA library by 515-fold. Cells with successful surface display of the Fab were isolated using fluorescence activated cell sorting (FACS), with 55% of the total cell population scored as display-positive. The library was then incubated with 1 nM of the parental Fab’s cognate ligand and cells with equivalent or higher ligand binding signal relative to parent were collected (7.5% of singlet population, **Supplemental Fig. 2a**). This permissive gating strategy allowed for recovery of variants with potential improvements in properties other than affinity. Enrichment for high-affinity clones was targeted in a second round of FACS, applying a 10x increase in antigen stringency (0.1 nM) and gating for higher ligand binding signal than parent (25.3% of singlet population, **Supplemental Fig. 2b**). Titration of antigen from 0.02 nM to 0.5 nM confirmed a 2.0- to 3.3-fold increase in binding signal relative to parent **(Fig. 2).**

**Figure 2:**
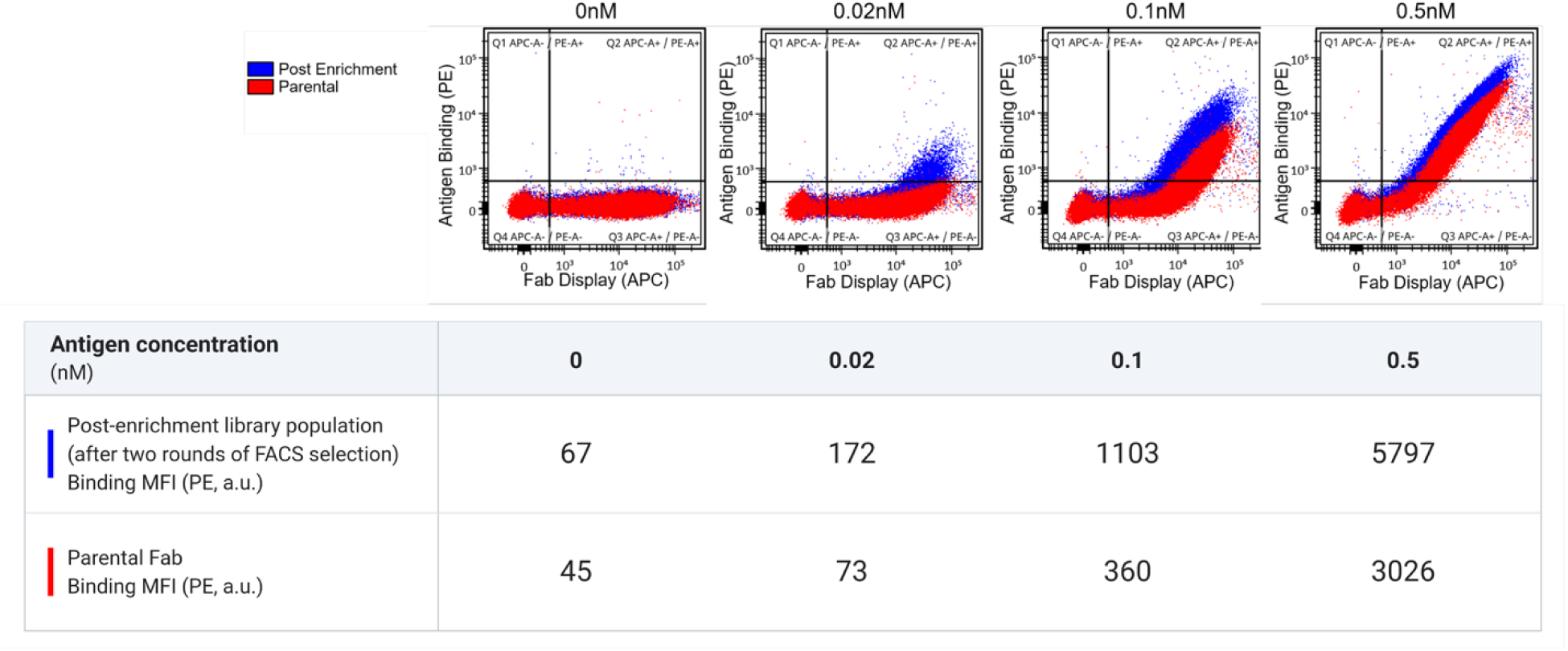
Antigen titration shows enhanced binding by the FACS-enriched Fab library population relative to the parental Fab. Representative flow-cytometry profiles show antigen binding signal (phycoerythrin, PE) versus Fab display signal (allophycocyanin, APC) at antigen concentrations of 0, 0.02, 0.1 and 0.5 nM. The PE-to-APC median fluorescent intensity (MFI) ratio (arbitrary units) was up to 3.3-fold higher in the enriched population than in the parental Fab control.

Nanopore sequencing was used to quantify sequence enrichment in the populations with binding equivalent to or better than that of the parent, relative to the display-positive fraction **(Supplemental Fig. 1).** Molecules were ranked using a pseudo-Z-score to identify designs with the strongest binding signal in each sample. Of 9334 designs with at least 5 reads in the 1 nM display pool, 1641 (17.5%) ranked at or above the binding signal of the most abundant parental variant in the library. In the 0.1 nM condition, all parental replicates were de-enriched, as this concentration is lower than the parental molecule’s measured K_D_. After accounting for parental depletion, 467 (5%) were found to be enriched for binding which is predictive of improved affinity relative to the parental molecule. The top-ranked designs in the three enrichment pools were selected for functional validation, yielding a final set of 380 non-parental designs (**Fig. 3a**). Four codon-distinct variants of the parental control antibody were added to yield 384 total samples for functional validation. Within this set of designs, selected based on binding signal alone, 94.5% of candidates carried at least one mutation on each of the VH and VL chains (**Supplemental Fig. 3a**), highlighting the value of Accordion Cloning for efficiently sampling designs that modify both chains simultaneously. The final selection contained 1 to 13 mutations relative to the parent (median 7), a mutational distance from parent difficult to achieve by traditional methods of library generation such as combinatorial CDR scanning (**Supplemental Fig. 3b)**. Together, these data demonstrate that the combined design, cloning, and display strategies can efficiently generate and prioritize variants with improved predicted affinity relative to parent, that would have been otherwise unscreenable with degenerate or combinatorial libraries.

**Figure 3:**
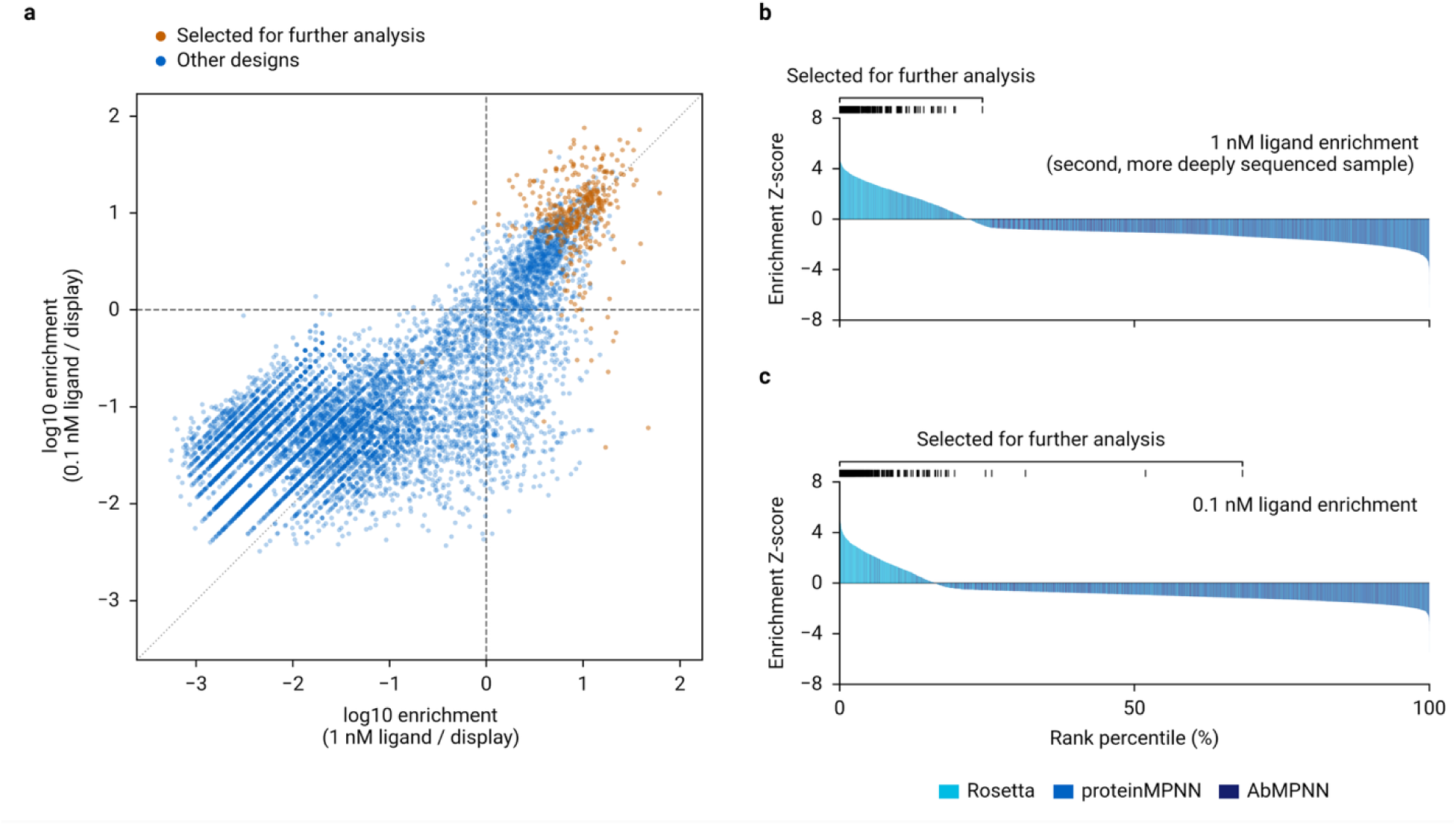
Selection of variants with retained or improved target binding for clonal validation. **(a)** Nanopore sequencing was used to quantify the representation of designs in the parental-like (1 nM) and high-stringency (0.1 nM) ligand-binding populations. Nanopore read counts from these populations were normalized to counts from the naïve library display fraction to identify variants retaining target binding. Designs with the strongest binding signals under one or both conditions were selected for further characterization in clonal expression and analysis. (**b)** Designs with strong retained-binding signal were predominantly the result of Rosetta design workflow, while MPNN-based designs were less likely to retain binding. (**c)** This trend was also observed in the high-stringency condition.

### Biophysical Characterization and Functional Validation of Lead Molecules

To assess the biophysical characteristics of the selected variants and controls, sequences were individually cloned, validated by high-accuracy short-read NGS, expressed in CHO cells, purified, and subjected to high-throughput analytical methods for affinity, yield, and aggregation **(Fig. 4a-c)**, with protein identities confirmed by mass spectrometry. Of the 380 test sequences, 47% performed equal to or better than the parent across all measured biophysical characteristics, with 39% demonstrating at least 20% improved affinity and 6 molecules exhibiting K_D_ a full order of magnitude lower than parent.

**Figure 4:**
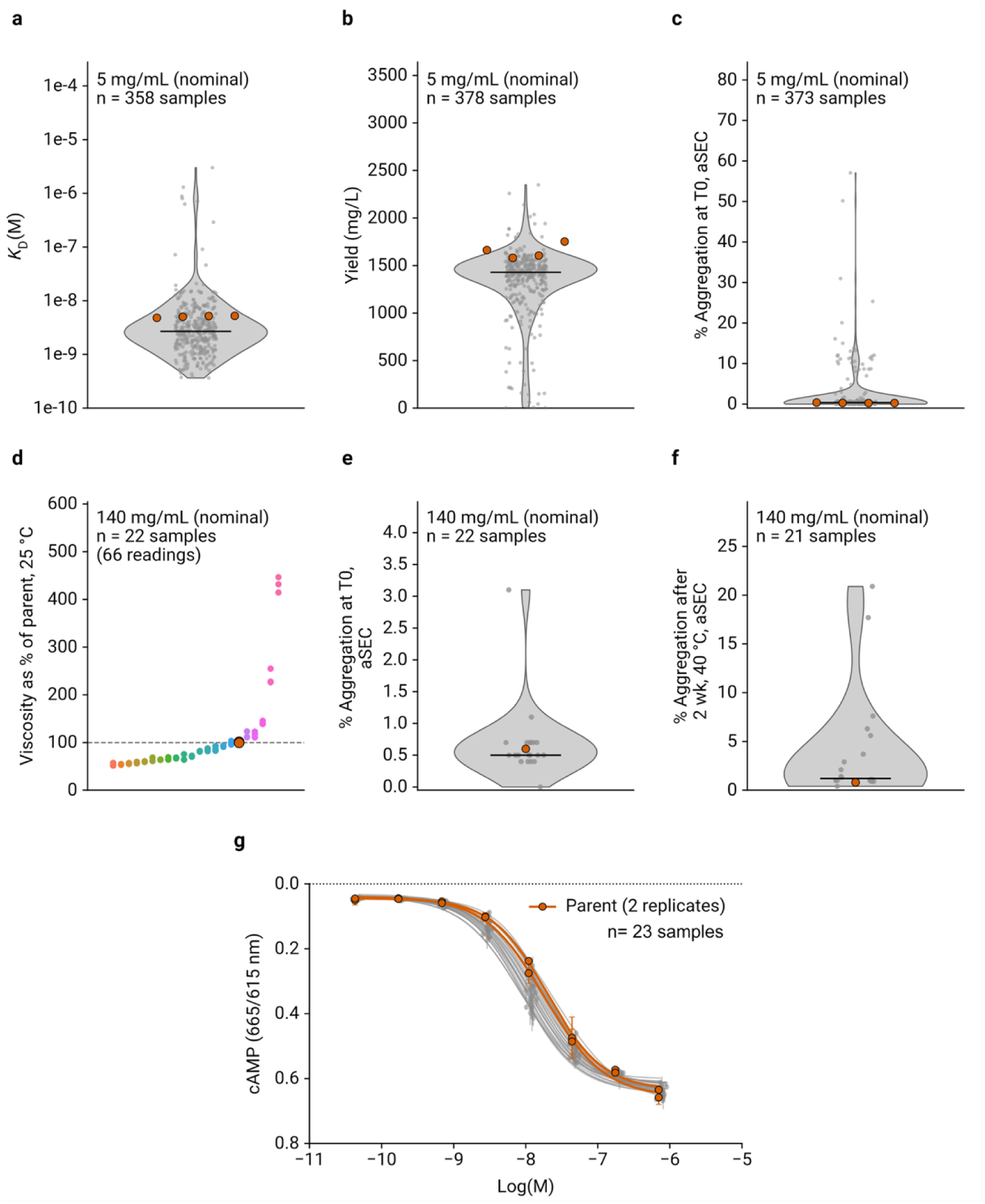
Biophysical characterization of selected clonal variants. An initial panel of 380 variants and four parental controls underwent biophysical screening, at a nominal concentration of 5 mg/mL. All values are single measurements from standardized high-throughput pipeline assays. As a high-throughput screening panel, occasional sample dropouts were not repeated. A follow-up panel of 21 variants and one parental control was formulated at 140 mg/mL nominal concentration for additional studies. Orange circles indicate the parental control. **(a):** Affinity measurement (K_D_) of 358 molecules, including 4 replicates of the parental mAb. **(b):** Protein A yields (mg/L) of 378 molecules, including 4 parents. **(c):** Percent aggregation for 373 molecules, including 4 parents by analytical size exclusion chromatography. **(d):** Viscosity of 22 molecules including one parental control, formulated at 140 mg/mL and measured at 25°C. Data represent three independent assays of viscosity on one set of molecules, with each triplicate set plotted as a vertical stack and differentiated by color. The 21 variants had a median viscosity of 71% that of the parent, with 10/21 variants bearing a 32%-46% reduction in viscosity compared to parent. **(e):** Percent aggregation at T0 of 22 molecules including one parental control, formulated at 140 mg/mL. **(f):** Percent aggregation after 2 weeks heat stress at 40°C of 21 molecules including one parental control, formulated at 140 mg/mL. **(g)**: Functional activity of 21 selected clonal variants and two replicates of the parent. Molecules were evaluated for ability to antagonize the target receptor in a cell-based assay in the presence of stimulatory ligand. 293T cells expressing the target receptor were stimulated with ligand to induce cAMP production. Antagonist mAbs block ligand binding to receptor, reducing cAMP production in a dose-dependent manner to produce an inversely proportional TR-FRET signal. All molecules showed antagonism activity comparable to parental control. Each data point represents the mean of three technical replicates, and error bars indicate the standard deviation. Parental control is shown in black circles.

Solution viscosity is a manufacturing liability of particular interest for these molecules because the parent displays high viscosity and previous efforts to lower the viscosity were refractory. To assess this parameter, 21 molecules from the first panel, selected by multiparameter consideration (see Methods) and including a diversity of designed residues, were formulated at high concentration (140 mg/mL) to test solution viscosity. Of the 21 test molecules, 16 showed reductions in viscosity of up to 46% compared to parent (**Fig. 4d**). Of ten molecules with meaningfully reduced viscosity (at least 30% lower than parent), six designs showed no new physical liabilities (including high concentration aggregation after heat stress, **Fig. 4e-f**). Interestingly, two molecules displayed a greater than twofold increase in viscosity relative to parent. While there were no obvious mutation signals among the molecules with lowered viscosity, the two molecules with notably higher viscosity shared a set of five light chain mutations that, while present as individual mutations in other molecules, were only present as a set of linked mutations in these two molecules (out of the set of 21). While this result does not prove a causal sequence-function relationship, it points to both the importance and challenge of predicting viscosity from primary sequence ^15, 16^. The 21 molecules were also characterized for functional activity by testing antagonism of their target receptor to suppress cAMP generation in cells stimulated by target ligand. All 21 performed equivalently to parent (**Fig. 4g**), indicating that this methodology can indeed sample and improve on a property of interest (viscosity) with no impact on function or favorable biophysical properties.

## Discussion

Industrial antibody optimization workflows must deliver development-ready molecules within therapeutically relevant timelines. Lead molecules derived from animal immunization ^17, 18^ or *de novo* antibody design methods ^19^ rarely meet full therapeutic development criteria without further property optimization. Moderate-scale diversification (10^2^-10^5^ variants), enabled by protein design and engineering, can close this gap by using whole-molecule scoring to efficiently sample plausible antibody sequences with multi-residue substitutions not captured in conventional optimization workflows. Targeted pursuit of rare or difficult molecular properties can be achieved by this rational sequence exploration, which requires defined libraries.

This work demonstrates assembly of a defined mAb library at 10^4^ scale from a 500 nt commercially synthesized gene pool. The full antibody binding interface was engineered as a single functional VH:VL unit without combinatorial reassortment. Accordion Cloning was used to maintain direct physical linkage between designed VH:VL pairs throughout the entirety of library construction, eliminating experimental and computational challenges associated with indirect or combinatorial pairing. The workflow was time-efficient (1 week for cloning), cost-efficient, and compatible with industrial antibody optimization workflows. This approach can be scaled beyond 12K sequences; this library size was chosen to keep the cost of the pilot study reasonable and does not reflect a constraint of cloning, yeast display, or sequencing. The Accordion Cloning library was high quality, with 98% of designs represented in the final yeast display-positive library. Of the 90% of Nanopore reads in the yeast display-positive library that were full-length, 99% matched an expected reference sequence, indicating absence of chimeric species. Importantly, this demonstrates success in preserving intended VH:VL linkages through the cloning process. Of note, an alternative approach to the one presented herein was recently published that showed failure to obtain a defined mAb library, with 95% of final sequences arising from unintended chimeric pairings of CDRs ^20^.

The designs identified from yeast display screening included clones with improved affinity relative to the parent, as well as mitigation of solution viscosity, a limiting liability. Other properties of interest remained unperturbed. This result indicates that diversification guided by protein stability and general plausibility considerations, without specific aims to improve particular developability attributes, can be a productive strategy to engineer improvements in therapeutic mAbs.

This workflow used an experimental Fab:target structure as the starting point for computational design. While this likely improved hit rates, libraries derived from sequence-only inputs or predicted antibody-antigen complexes are also compatible with Accordion Cloning if the design is constrained to CDR residues. Indeed, recent improvements in structure prediction of antibody:antigen complexes show this *in silico* approach may already be tractable ^21–23^.

Designs were generated by both conventional, physics-based protein modelling (RosettaAntibodyDesign) and a widely adopted deep learning-based model (proteinMPNN), using the original weights and an antibody-specific fine-tuned weights set (AbMPNN). We found that designs generated using Rosetta were more likely to retain target binding in yeast display than designs generated with either proteinMPNN model (**Fig. 3b,c**). This could reflect that these deep learning models do not adequately capture affinity-relevant interactions, while Rosetta retains some implicit understanding of binding energetics from its physics-based scoring function. This work highlights the continued value in biophysical-based modelling and design paradigms alongside the new generations of AI/ML based protein modelling technologies.

Elaborations on Accordion cloning have the potential to greatly expand the utility of the method and the explorable sequence space. One application of significant interest would be to clone multiple sets of constant regions to a DNA pool split into multiple sub-pools. For example, this could allow exploration of multiple frameworks within an antibody library. An iteration on this could entail treating the constant regions as mini-libraries with their own diversity, thereby enabling exploration of framework mutations within the context of specific VH:VL design pairings. Accordion Cloning could be also used to apply specific barcodes at a distance to variable regions without requiring a sequencing step to learn the barcode pairings. For example, the initial gene pool could encode antibody variable regions appended to specific barcodes, and subsequent insertion of constant sequence, e.g. an Fc region, could be achieved without losing the linkage between variable region and barcode. Finally, Accordion Cloning could also be applied to non-antibody molecules, such as enzymes with variable loops, or multidomain proteins. There is no conceptual limit on the length of the constant regions, permitting linked exploration of sequences separated by large distances.

In summary, this work represents a substantial advance in the efficient and accurate assembly of defined mAb libraries. It demonstrates the effectiveness of the approach in simultaneous single-cycle affinity maturation and viscosity improvements for a mAb of clinical interest. Accordion Cloning also represents a flexible and future-adaptable cloning technique that significantly expands DNA assembly capabilities for the rapidly advancing field of computational protein design.

## Acknowledgements

The authors would like to thank the following scientists for their work on the pipeline analytics: Jeanine Ruiz, Mukta Vazir, Qiang Xiao, Angel Gonzalez, Amanda Nguyen, Amy Lee, Brandon Malone, Brittany Lam, Jacopo Airapetyan, Jones Chow, Lexie Sather, Mason Xue, Tae Yoon Kim, Travis Uslan, and Yang Li. We thank Gamze Camdere Tapia for helpful comments in the production of this manuscript, and Mani Jain for assistance with viscosity predictions.

## Extended Figures and Tables

**Supplemental Table 1:** Assessment of DNA library quality by NGS. Raw Nanopore reads were passed through a staged filter that removed, in successive order, reads that did not map to any reference, reads that mapped but covered less than 90% of the reference sequence, and reads that met coverage threshold but failed to reach at least 90% sequence identity to the mapped reference. Gene pools 1 and 2 are the commercial gene pools as received from Twist Bioscience. These two 6000-sequence gene pools were combined to make a single 12,000-sequence library. The Post-Cloning pool represents the final cloned library prior to transformation in yeast. The Display + pool is the library recovered from the yeast population with successful surface display of the Fv.

| Sample | total_reads | qc_unmapped | qc_failed_coverage | qc_failed_identity | qc_passed_identity | num_ref | avg_alignment_len | **% mapped** | **% mapped reads meeting 90% coverage** | **% full coverage reads meeting 90% identity** |
|---|---|---|---|---|---|---|---|---|---|---|
| **Commercial Gene Pool 1** | 729153 | 41541 | 93634 | 23515 | 570463 | 6000 | 551 | **94.3** | **86.4** | **96.0** |
| **Commercial Gene Pool 2** | 539625 | 22297 | 68634 | 21989 | 426705 | 6000 | 551 | **95.9** | **86.7** | **95.1** |
| **Post-Cloning** | 1442205 | 341435 | 244869 | 36843 | 819058 | 12000 | 946 | **76.3** | **77.8** | **95.7** |
| **Yeast Display+ pool (50% downsampled)** | 235979 | 679 | 23249 | 1542 | 210509 | 12000 | 1859 | **99.7** | **90.1** | **99.3** |

**Supplemental Figure 1:**
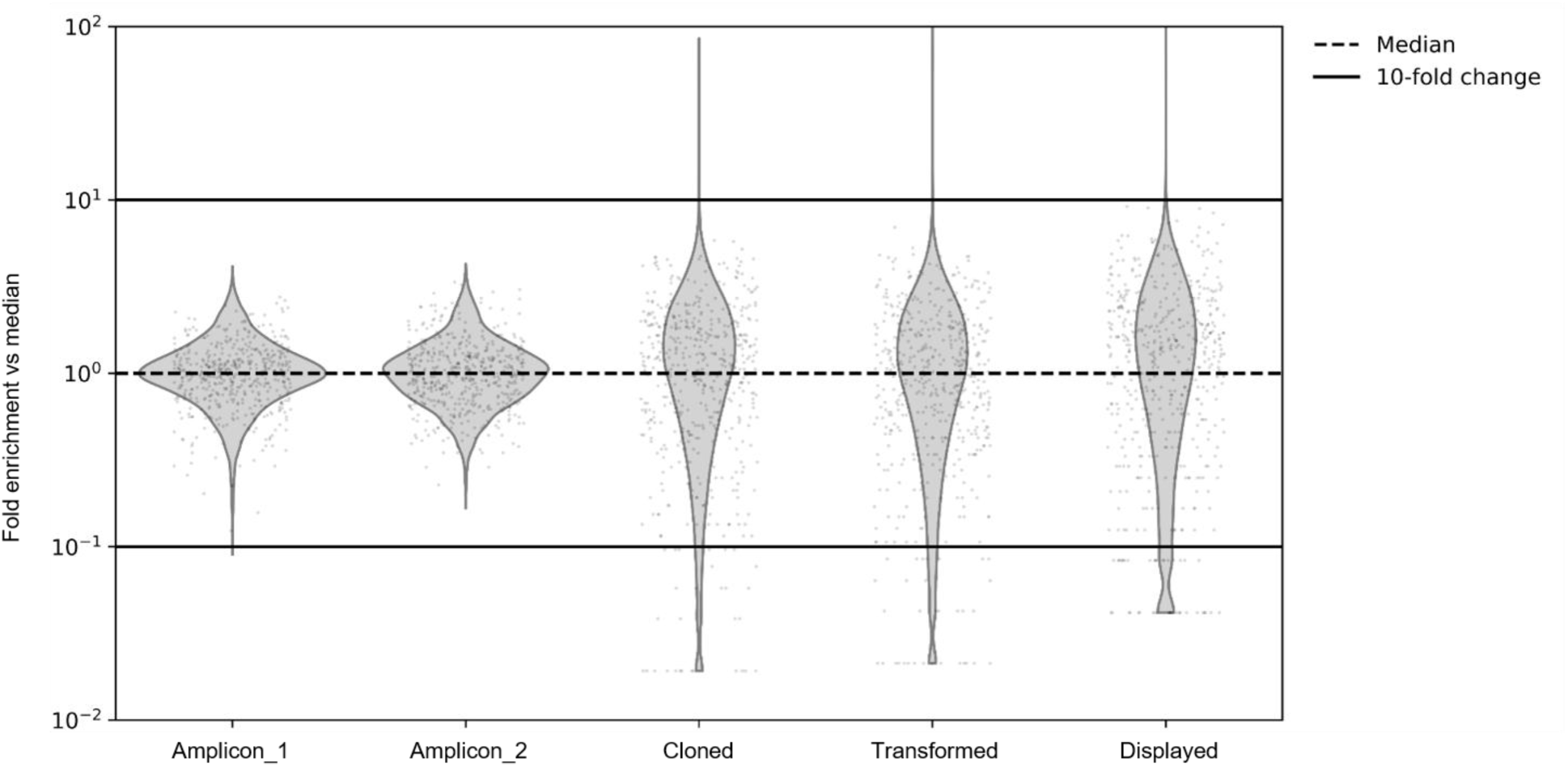
Fold enrichment of each reference sequence per sample relative to the median read count. Amplicon_1 and Amplicon_2 samples were sequencing runs of the originally commercial gene pools, which were ordered as two 6,000-sequence pools. Cloning, yeast display-transformed library, and yeast display-positive samples were sequencing runs of the combined gene pools representing the full 12,000 sequences. The “Cloned” sample is the library after addition of both Framework 3 inserts. The “Transformed” sample is the library after homologous recombination with the bidirectional promoter in yeast. The “Displayed” sample is the library from the display-positive yeast population. The plots demonstrate that coverage was uniform across all sequenced references, with 100%, 88.1%, 91.7%, and 84.2% of references within 0.1–10x enrichment for amplicons, cloning, the yeast display-transformed library, and yeast display-positive cells, respectively.

**Supplemental Figure 2:**
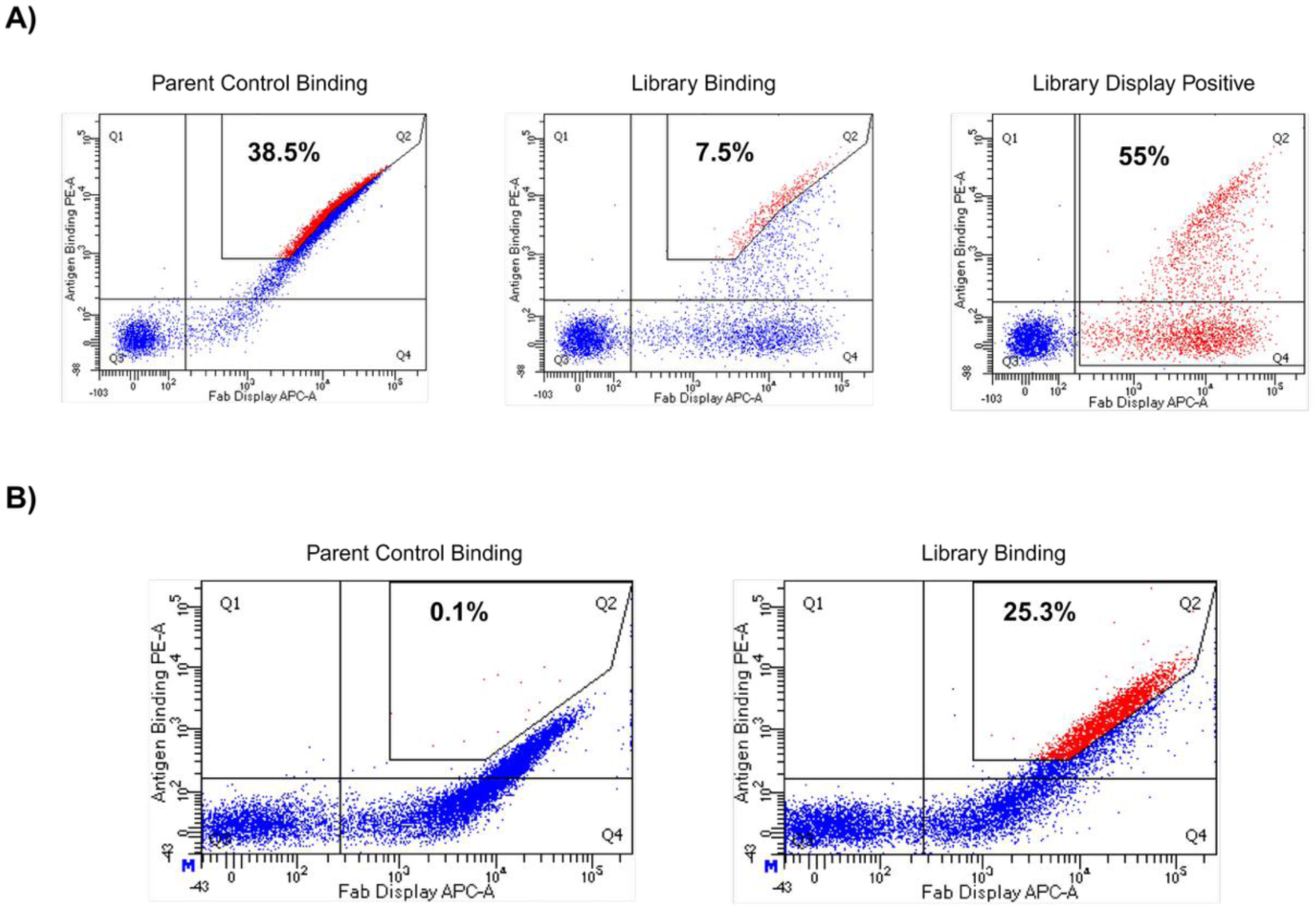
FACS enrichment of the yeast-displayed library. (**a)** The library was sorted at 1 nM antigen. A PE-positive/APC-positive gate collected variants with binding signals comparable to or greater than those of the parental control. An APC-positive gate was also used to collect display-positive cells. (**b)** The population recovered after the first sort was sorted at a more stringent antigen concentration of 0.1 nM. Variants with detectable binding at 0.1 nM and an enhanced PE-positive/APC-positive fluorescence signal relative to the parental control were collected.

**Supplemental Figure 3:**
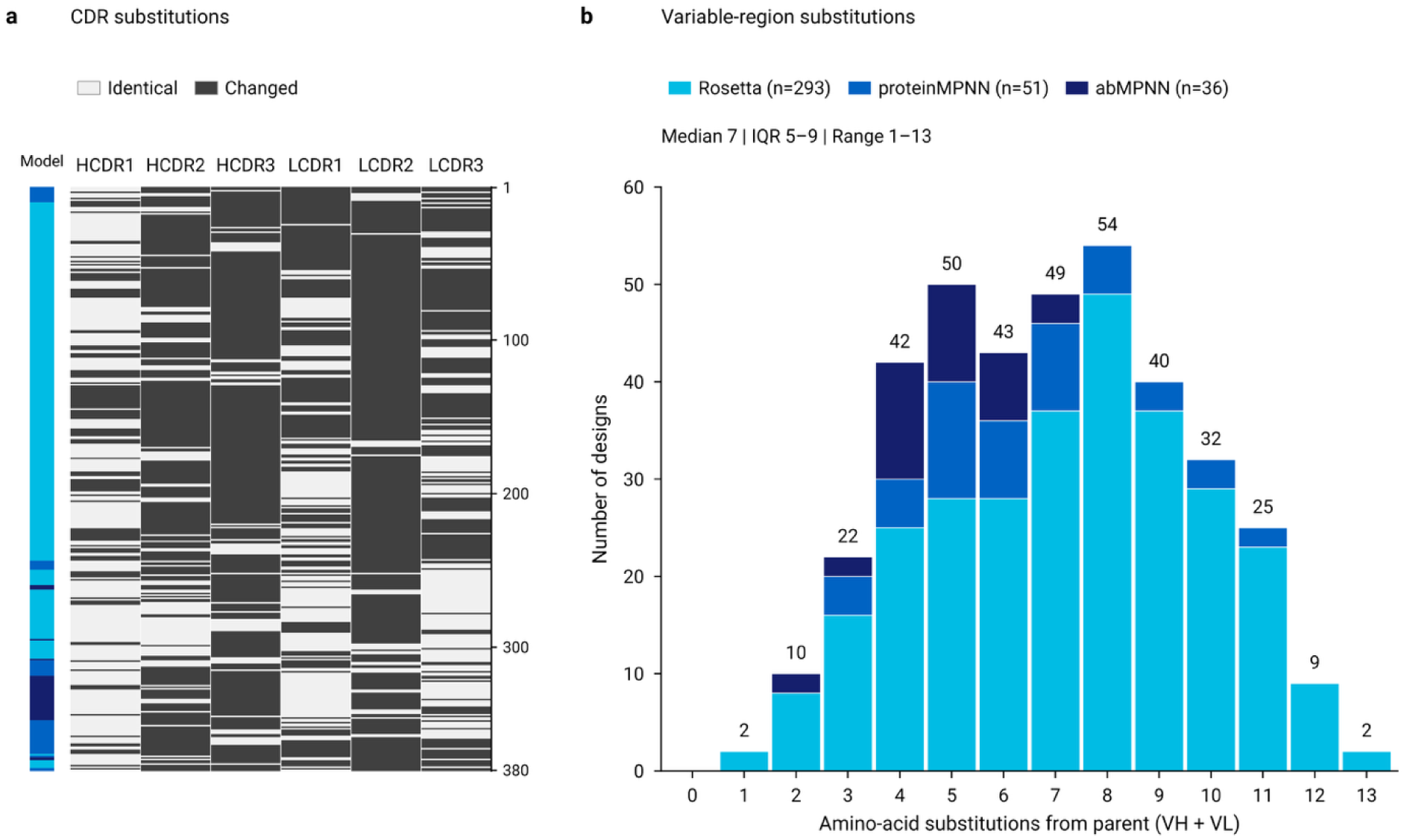
Mutational profiles of the 380 designs selected for biophysical characterization. Prioritization of the 380 designs from the yeast display libraries was based solely on binding signal above background and relative to parent. **(a)** Selected designs carried mutations across all 6 CDRs, and almost all selected designs contained mutations on both heavy and light chains. **(b)** The selected designs sampled 1-13 mutations to the parent with a median of 7. These designs with the strongest retained ligand binding signal were predominantly from the RosettaAntibodyDesign stream.

**Supplemental Figure 4:**
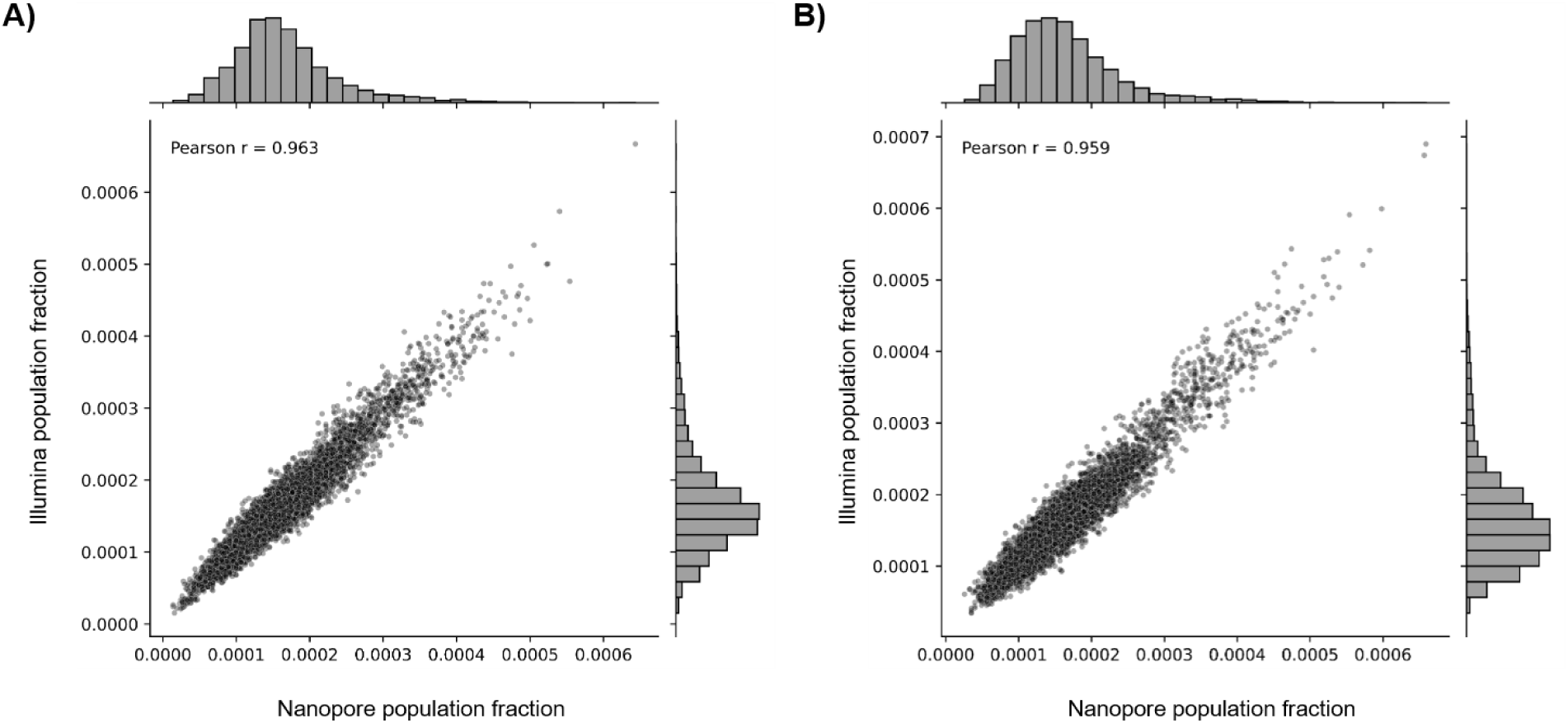
Short read and long read sequencing yield concordant reference counts. Read counts for the 6,000 references in Amplicon 1 (**a**) and Amplicon 2 (**b**) were highly correlated between Illumina and Oxford Nanopore NGS libraries. These amplicons represent the initial amplifications of the two original 6000-member gene pools. The high correlation indicates that both methods consistently assign reads to the expected reference sequences, despite the lower per-read accuracy of long-read sequencing. This result supports using long-read sequencing to analyze paired VH:VL libraries longer than the practical read length of short-read sequencing (>500 nt).

**Supplemental Figure 5:**
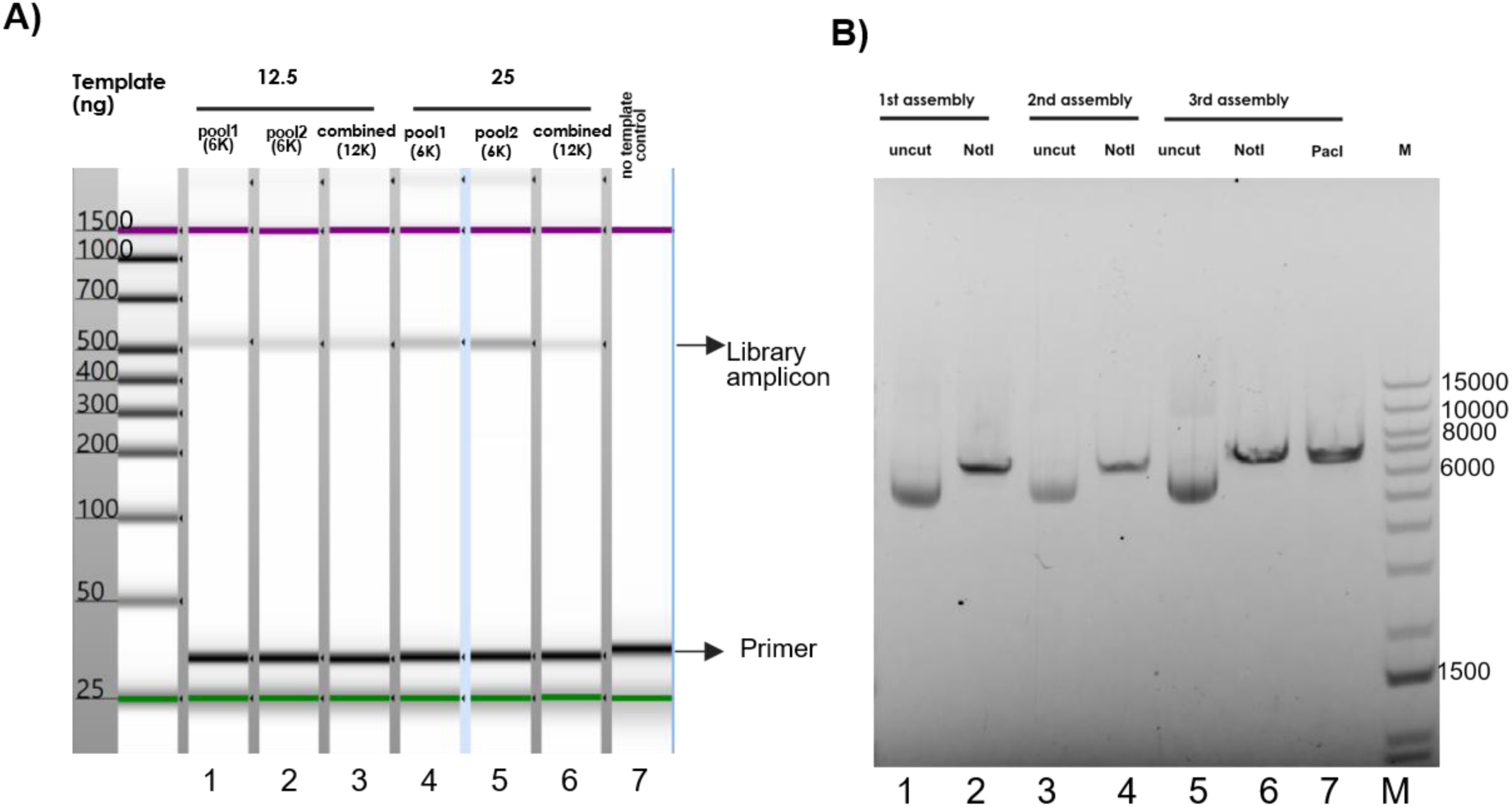
PCR Amplification and Accordion Cloning of the library pools. **(a):** Amplification of commercially synthesized gene pools. Lanes 1-3: 12.5ng template DNA (pool 1 = 6,000 sequences, pool 2 = 6,000 sequences, combined pool = 12,000 sequences). Lane 4-6: 25ng template DNA, same pools. Lane 7 is a no-template control. Expected amplicon size is 560 nt; primer band is observed at 35 nt. **(b):** Library after each assembly cloning step. The libraries were linearized for Nanopore sequencing by NotI or for homologous recombination in yeast by PacI. Lane 1-2: after first assembly round (insertion into yeast display vector). Lane 3-4: after second assembly round (insertion of first Framework 3). Lane 5-6: after third round (insertion of second Framework 3). Libraries are fully linearized as shown by gel shift to slower migration.

## MATERIALS AND METHODS

### Use of LLMs

LLMs were used to make minor edits on grammar and clarity in the Figure Legends and select sentences within the manuscript. Some python plotting scripts were assembled using the assistance of a local agent. LLMs were not used for extensive editing, nor for any other purpose in this work.

### Computational Design Strategy

A Generate -Score - Curate paradigm was used to design alternate sequences for the mAb of interest. Starting from a proprietary crystal structure of the Fab:target complex, 96 decoys were prepared using RosettaRelax (example script below) and model with the lowest energy was selected to serve as the base for design. Pilot design runs using RosettaAntibodyDesign and proteinMPNN were carried out using this structure as input, permitting all residues as designable within the North-definition CDRs by default (RosettaAntibodyDesign) or by specifying the CDRs using a designable mask for the same residues (proteinMPNN). In both methods, sequences containing non-parental cysteines or NX(S/T) motifs were excluded, either by directly rejecting the sequence in the sampling process, or through application of a score penalty on trajectories that sampled the sequence pattern. Parallel runs were scaled up using the default weights for proteinMPNN as well as the fine-tuned AbMPNN weights. Additional sampling constraints were applied using a score penalty that favored the native sequence (RosettaAntibodyDesign) or a weight on a PSSM representing the input sequence (proteinMPNN), and multiple weights were sampled in each method to ensure a sweep of these metaparameters in design.

Following scale-up of sequence design using both methods, the output sequences were extracted and merged from output files, deduplicated, and scored using the VH and VL models of the AbLang protein language model. Sequences with high joint AbLang log-likelihood were used to enrich for high-probability sequences for inclusion into the experimental display library.

Selection logic for sub-batches of designs are captured in **Supplementary Table 2**. A distance-aware select-and-remove algorithm was deployed to ensure diversity in selected sequences following hard filtering for each subset of designs, in a method similar to that published more recently ^24^. 9960 unique designs were selected across the sub-batches, and 2000 highest-priority designs were added to the library in duplicate for redundancy and for testing of the display system robustness. Nucleotide sequences for selected designs were then assembled using the nucleotide sequence of the parental sequence, with the designable CDR residues independently codon-optimized using a deployment of DNAChisel, excluding workflow relevant restriction enzyme sequences (BsmBI, BsaI, BbsI, NotI, and PacI) as well as avoidance of other known problematic sequence motifs. The gene pool constructs for all designs in the library were assembled by combining the nucleotide sequence for each independently optimized design with the frameworks, primer toeholds, stuffer and restriction sites, to reconstitute the appropriate DNA sequence for order (cloning-enabling sequences are provided in **Supplementary Table 3**).

### Example scripts

#### Rosetta Relax, used for input structure preparation

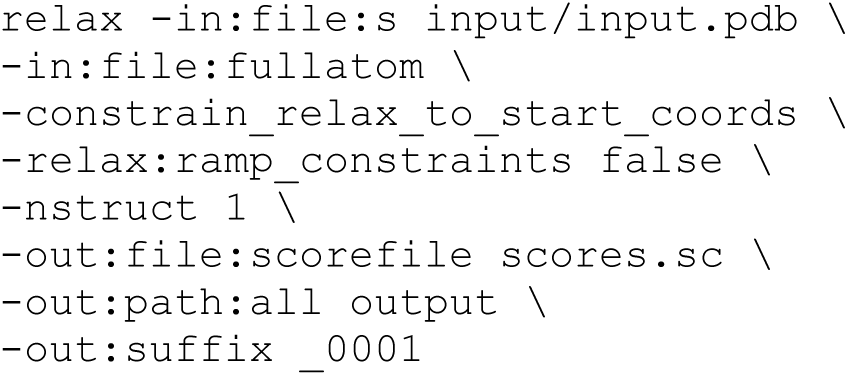

#### RosettaAntibodyDesign run command

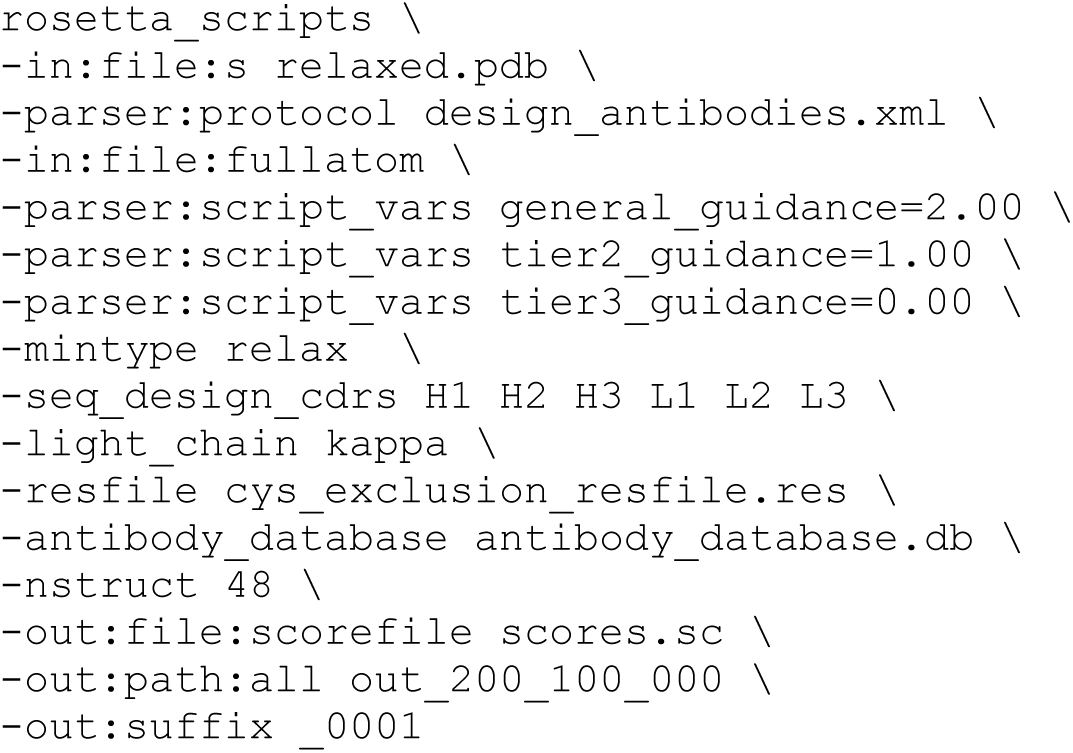

#### design_antibodies.xml

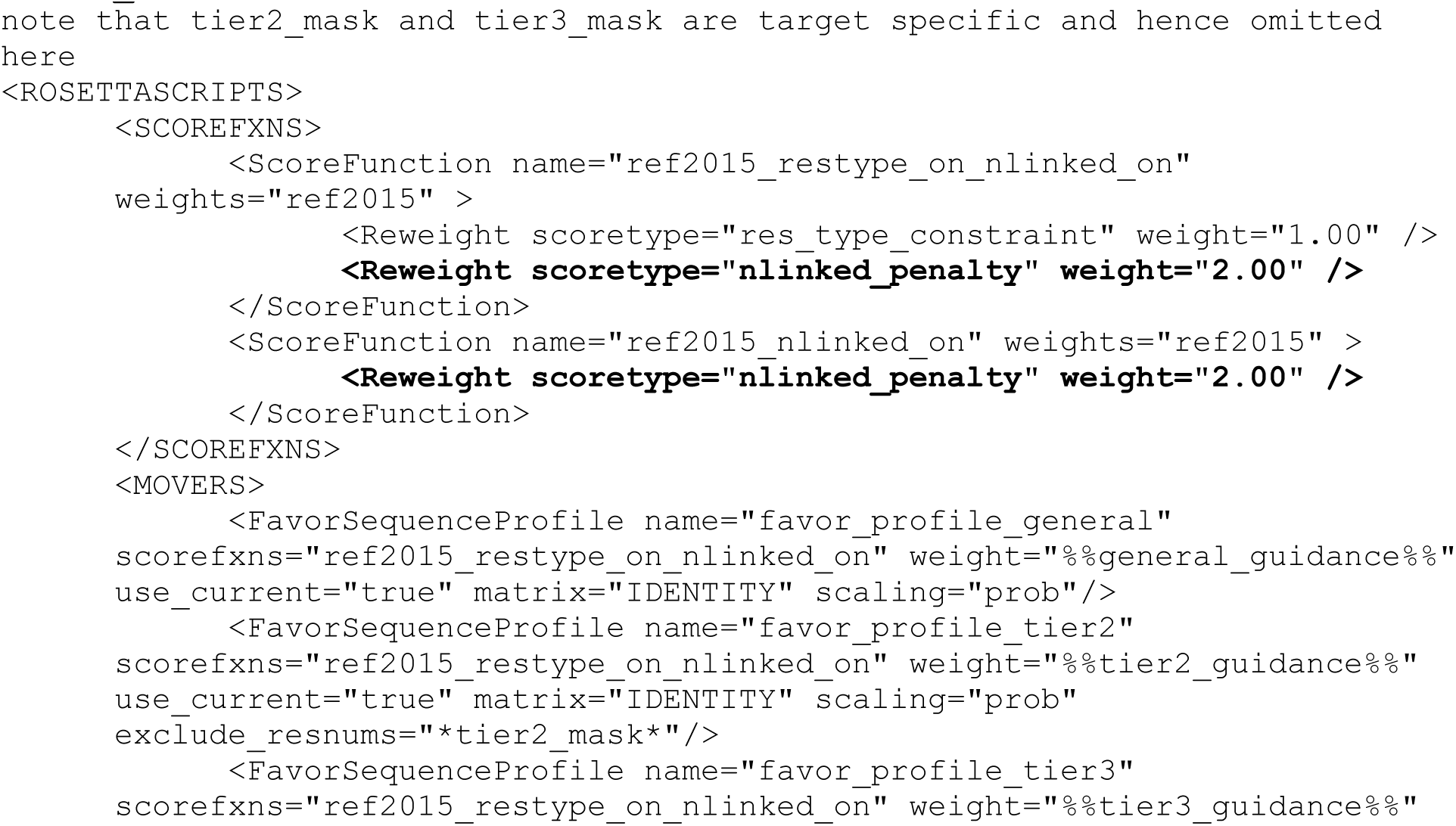
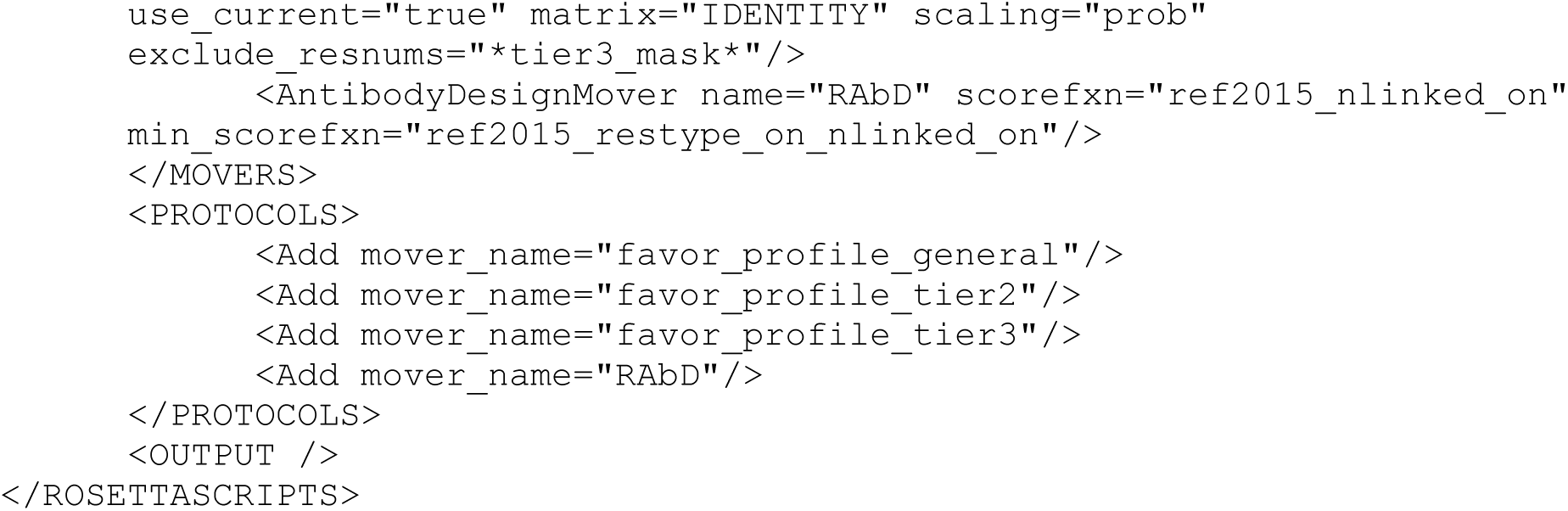

#### cys_exclusion_resfile.res

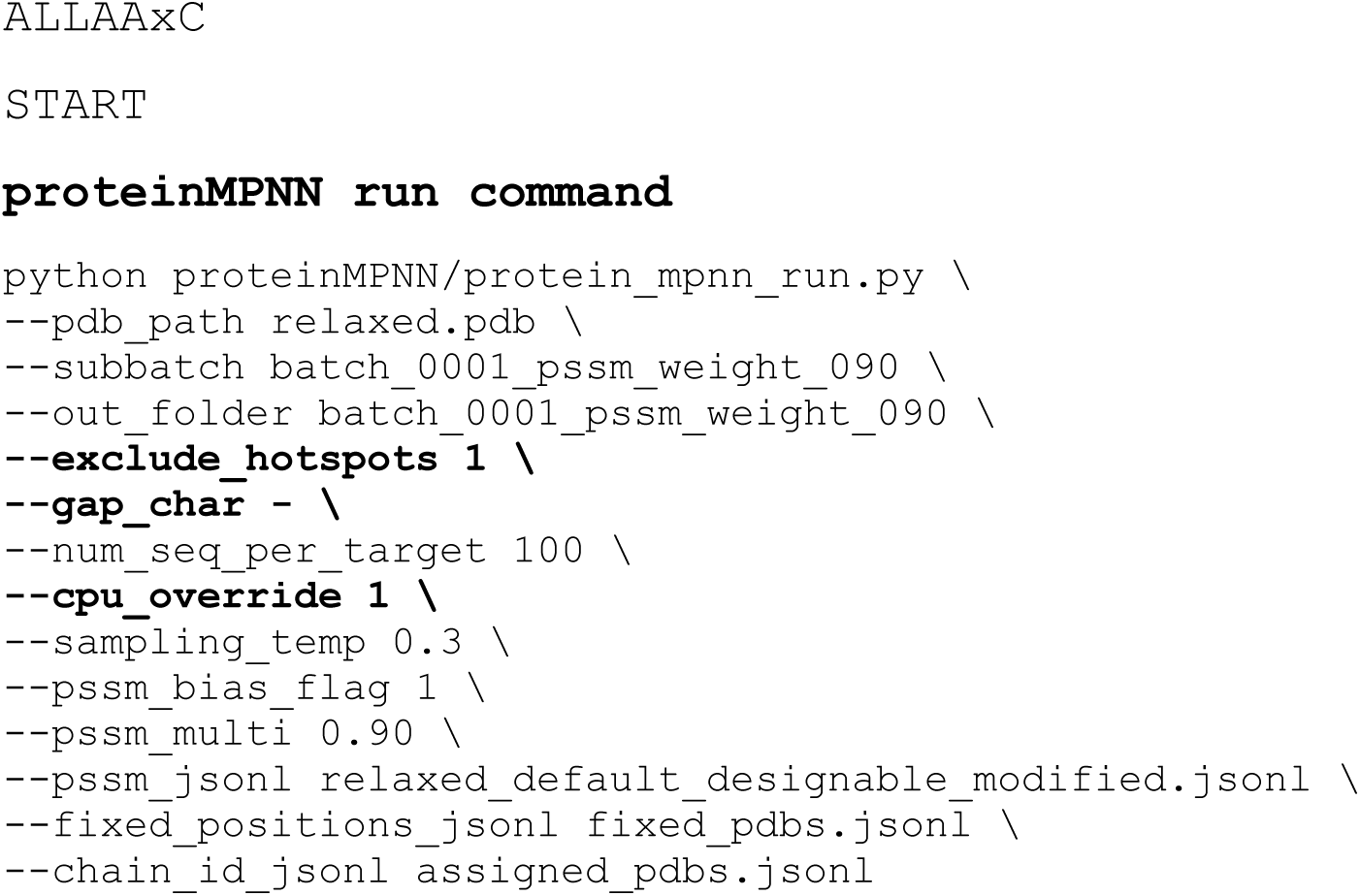

abmpnn runs: included --model_name abmpnn as an additional flag

### Distance-aware sample-and-remove Algorithm (pseudocode)

Iteratively select sequences and exclude nearby candidates. Use mutational edit distance in this work.

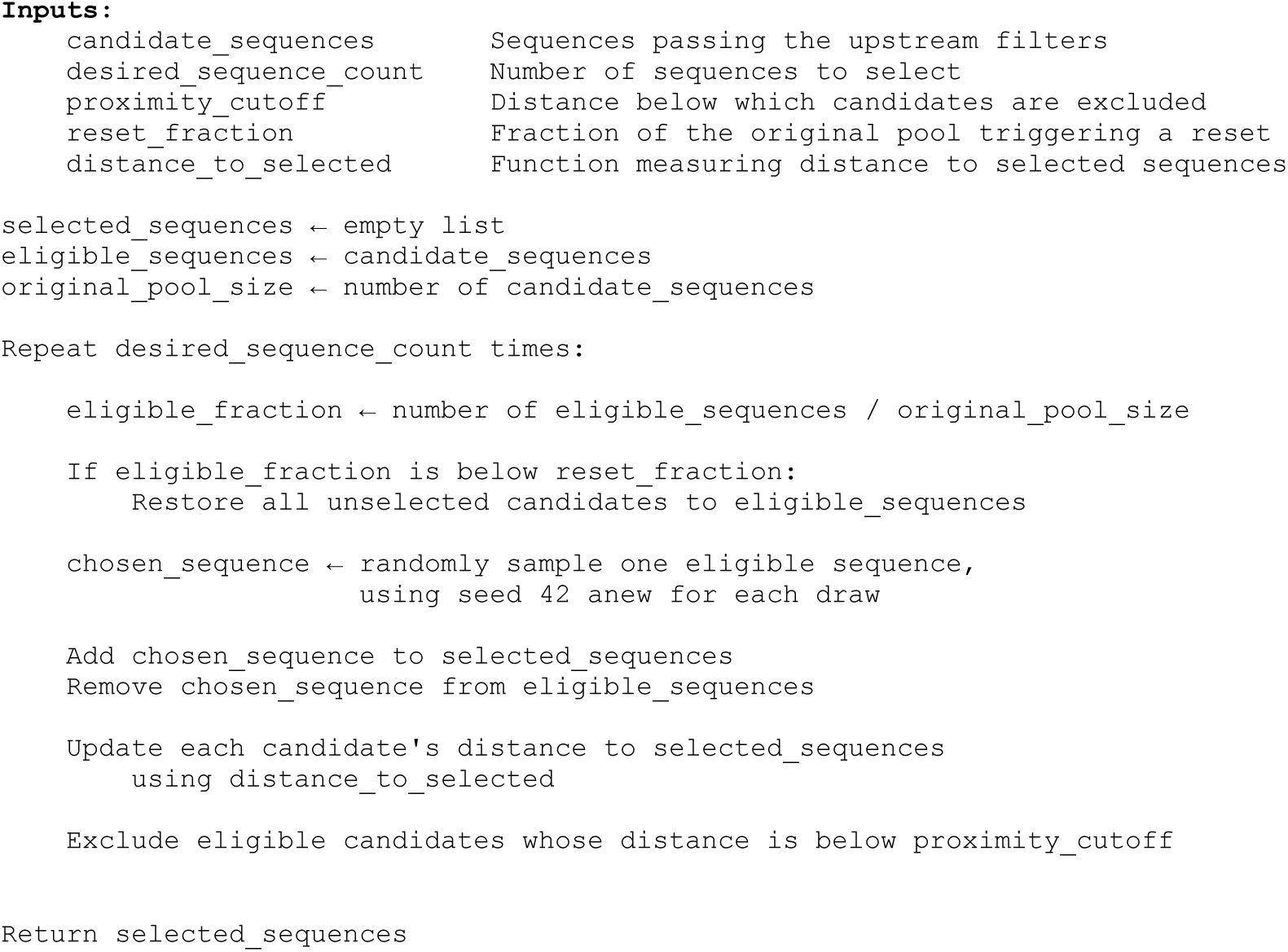

**Supplementary Table 2:**
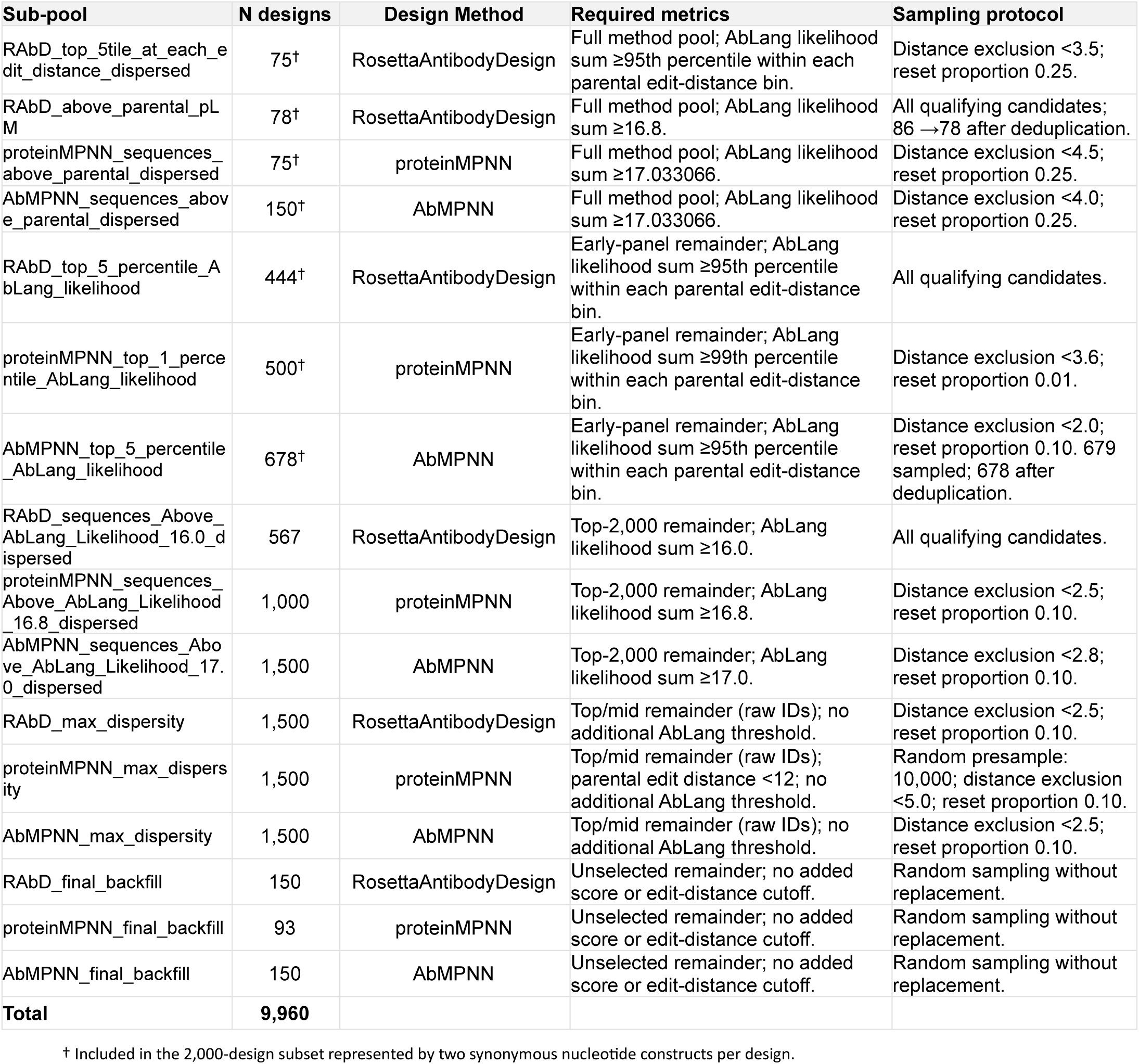
Sub-batches of selected designs from RosettaAntibodyDesign, proteinMPNN and AbMPNN design pools

### Accordion Cloning

#### Gene pool design

Two multiplex gene fragment pools were ordered from Twist Bioscience, each containing 6,000 double-stranded DNA sequences, which were combined to a single 12,000 sequence pool. The gene pool sequences contained a 460 nt region encoding the designed library flanked by 20 nt primer sites for PCR amplification.

The DNA fragment for the designs of interest was constructed by combining the VH and reverse complement VL genes in a divergent, head-to-head orientation, which ultimately permitted the construction of a bidirectional promoter-driven display of Fab molecules in yeast display (**Fig. 1b**). The DNA fragments representing the designs contained all six CDR regions, Framework 2 (FR2) for each V-domain, compatible overlaps to permit PCR-based addition of Frameworks 4 (FR4), stuffers for Golden Gate cloning ^25^ based insertion of cognate Frameworks 3 (FR3) for each domain, and sequences for homologous recombination-based insertion of both Frameworks 1 (FR1) as well as the bidirectional promoter. The spacer between VH and VL domain contained a PacI restriction site for linearization prior to introduction into yeast, while BsaI and BbsI were used for the Golden Gate insertion of FR3 regions in two independent cloning steps. All constant regions from our design are provided in Supplemental Table 3.

Gene pool sequences were codon optimized using DNAChisel, excluding regions required to be constant such as stuffers, primer sites and homology arms. Optimization used human codon frequencies while excluding restriction sites required for downstream assembly, including BsmBI, BsaI, BbsI, NotI, and PacI. Sequences with an edit distance of less than 10 nt were re-optimized using alternative synonymous codons to improve nucleotide-level discrimination between closely related protein designs.

#### Engineering of yeast-display vector pFAb

A pFAb yeast-display vector containing a human light-chain constant region and human IgG1 CH1 domain fused to an HA-tagged α-agglutinin display protein was revised to exclude BsmBI, BsaI, BbsI, NotI, and PacI restriction sites to support library assembly. The library pool was cloned into this vector.

#### Construction of the bidirectional promoter fragment

A DNA fragment containing regulatory elements required for VH and VL expression was generated by nested PCR. The central fragment, amplified from a proprietary vector, contains the reverse complement ceruloplasmin signal sequence for light-chain expression, the GAL1–10 bidirectional promoter, and the defensin signal sequence in forward orientation for heavy-chain expression (**Supplemental Table 3**).

VL and VH FR1 sequences were added to the regulatory cassette by nested PCR. Nested PCR was performed using Platinum SuperFi II DNA polymerase (Thermo Fisher Scientific, cat.no. 12369050). All primers used in this process were ordered from Integrated DNA Technologies (IDT) as 100 nmol PAGE-purified DNA oligos (**Supplementary Table 3**).

The central region containing promoter and signal peptides was generated from a proprietary internal vector, pFAB4. The first PCR contained 10 ng of template plasmid and 0.5 µM inner primers in a 20 µL reaction. The second PCR used 5uL of the previous reaction as template and 2.5 uM outer primers in a 50 µL reaction. Cycling conditions for both reactions were 98°C for 30 s, followed by 30 cycles of 98°C for 10 s, 60°C for 10 s, 72°C for 45 s with a final incubation at 72°C for 5 min and a 4°C hold. A ∼900 nt product was isolated by agarose gel electrophoresis, purified using a QIAquick Gel Extraction Kit (Qiagen, cat.no.28704), and sequence verified by Sanger sequencing and/or Nanopore sequencing. The final product from this nested PCR contained 35-40 nt homology on each arm to the corresponding FR1 sequences in the gene pool fragments.

#### Amplification and flanking extension of the commercial gene pool

The starting gene pool was amplified by PCR to add VH/VL FR4 sequences and BsmBI sites for cloning into the yeast display vector. The two 6,000-member gene fragment pools from Twist were amplified either individually or combined as a single pool using Platinum SuperFi II DNA polymerase. Primer sequences are supplied in **Supplementary Table 3**. PCR reactions contained 12.5-25 ng template DNA and 2.5 µM primers. Cycling conditions were 98°C for 30 s followed by six cycles of 98°C for 10 s, 60°C for 20 s, and 72°C for 30 s, with a final extension at 72°C for 5 min. High primer concentration and low cycle number were used to minimize chimera formation.

PCR products were analyzed using an Agilent 4200 TapeStation with High Sensitivity D1000 ScreenTape (Agilent, cat.no. 5067-5584). The 560 nt product was purified using a MinElute PCR purification (Qiagen, cat.no.28004). Purified DNA was quantified using a Qubit 4 fluorometer with the Qubit 1× dsDNA High Sensitivity assay (Thermo Fisher Scientific, cat.no. Q33230) **(Supplementary Fig. 5).**

#### Cloning of the amplified gene pool into the yeast display vector

The amplified pool was cloned into the domesticated pFab yeast display vector using BsmBI Golden Gate assembly (New England Biolabs, E1602S). Reactions were performed in 10µL using 10ng amplicon insert and 20ng vector. Assembly was performed at 42°C for 2h followed by 60°C for 5 min and a 4°C hold. The insert: vector ratio was optimized to decrease the occurrence of chimeras through the cloning steps and minimize carry-through of plasmid without insert.

5 µL of the Golden Gate reaction was transformed into 50µL NEB 10-beta chemically competent *E. coli* (New England Biolab, cat.no. C3019H) according to the manufacturer’s protocol. 50 µL of transformation reaction was added to 950 uL NEB recovery medium and allowed to recover at 37C for 1 hr, 225 rpm. 1µL, 10µL and 25µL of the culture was plated on 100 mm Luria-Bertani agar plates with carbenicillin-100 (Teknova, cat.no. L1010) to estimate the library coverage through colony counting and cfu calculation. Picked colonies were also submitted for Sanger sequencing to inspect the rate of correctly ligated insert.

The remaining transformed culture was expanded in 150 mL Luria-Bertani broth (Teknova, cat.no.L8050) with carbenicillin-100 at 37°C for 18h with shaking 225 rpm and purified using a QIAGEN Plasmid Plus Maxi Kit (Qiagen, cat.no.12963). This was used as input for the subsequent assembly steps.

#### Sequential incorporation of VH and VL FR3

VH and VL FR3 sequences were ordered as double-stranded DNA fragments from Twist Bioscience and incorporated sequentially to preserve the predefined VH:VL associations encoded in the starting DNA pool **(Supplementary Table 3).** The VH FR3 sequence was flanked by BsaI sites and four-base overhangs complementary to the VH FR3 stuffer, while the VL sequence was constructed similarly but with BbsI restriction sites.

First, the VH FR3 stuffer sequence in the gene pool was replaced with the VH FR3 sequence using BsaI Golden Gate assembly (New England Biolabs, E1601S). Reactions were performed in 10 µL using a ratio of 1 nM insert to 1.5 nM library pool and incubated at 37°C for 2h followed by 60°C for 5 min. The resulting library was transformed into NEB 10-beta chemically competent *E. coli* (New England Biolab, cat.no.C3019H), a portion of which was plated for colony counting and cfu calculation with the rest inoculated for plasmid preparation as described above.

The VL FR3 was replaced in the same manner, substituting BbsI (New England Biolabs, R3539S). Transformation, plating and culture inoculation for plasmid purification was performed using the same conditions as for VH FR3 incorporation.

#### Linearization of the library pool for yeast homologous recombination

Following completion of the three Golden Gate assembly steps, the final pool library was linearized with PacI for homologous recombination with the nested-PCR amplified bidirectional promoter fragment. Digestion was performed in a 100 µL reaction containing 1× rCutSmart Buffer, 3 µL PacI restriction enzyme (New England Biolabs, cat.no.R0547S) and 30 ug of DNA, and incubated at 37°C for 1h. 3ul of the reaction was run on E-Gel™ NGS™ 0.8% Agarose Gels (Thermo Fisher Scientific, cat.no. A25798) for visual confirmation of linearization **(Supplemental Fig. 5).** The digested reaction was purified using QIAquick Gel Extraction Kit (Qiagen, cat.no.28104) and eluted in 30 uL water.

### Sample Preparation and Analysis for NGS

#### Amplicon preparation for Illumina and Nanopore sequencing

Side-by-side Illumina and Nanopore sequencing was completed using the PCR amplicon generated by amplification of the initial gene pool. (This amplification was the step which added FR4 and BsmB1 cloning sites to the library). Samples were purified by Qiagen MinElute purification column (Qiagen, cat.no.28206) and eluted in water.

#### Linearization for library pool for Nanopore sequencing

Library pools generated at each round of Golden Gate cloning were linearized with NotI for Nanopore sequencing. This site is located downstream of the huIgG1z CH1 domain. Digestion was performed in a 100 µL reaction containing 1× rCutSmart Buffer and 3 µL NotI restriction enzyme (New England Biolabs, cat.no. R3189S), incubated at 37°C for 1h. 3ul of the rection was run on E-Gel™ NGS™ 0.8% Agarose Gels (Thermo Fisher Scientific, cat.no. A25798) for visual confirmation of linearization **(Supplemental Figure 5).** The digested reaction was purified using QIAquick Gel Extraction Kit (Qiagen, cat.no.28104) and eluted in 30uL.

#### Amplicon from yeast display sorted pools for Nanopore sequencing

Plasmid DNA was isolated from the transformed yeast library and FACS sorted populations using the Zymoprep Yeast Plasmid Miniprep II kit (D2004, Zymo Research). Vector-specific primers were used to generate an amplicon containing the library sequence for Nanopore sequencing.

#### Validation of reference calling using long-read sequencing compared to short-read sequencing

Due to the length of the library sequences and the need to avoid fragmentation of the pool, Oxford Nanopore sequencing was used once the length exceeded 500 nt ^26^. Nanopore sequencing provides longer reads but lower per-read accuracy than short-read sequencing. Because codon optimization used for generation of the initial DNA pool maximized nucleotide-level differences among sequences, we expected reads could be accurately assigned to reference sequences even with lower basecalling fidelity. To validate the sequencing approach, long-read and short-read sequencing were compared using the unfragmented 500 nt pool obtained after the first cloning round, which is compatible with either approach. The two methods performed equivalently in terms of counting reads per reference, with correlation of R=0.96 (**Supplemental Fig. 4**).

### Oxford Nanopore sequencing library preparation

Cloning intermediates were assessed by Oxford Nanopore long read sequencing. Libraries were assembled per manufacturer’s instructions for native barcoded libraries (Native Barcoding Kit 96 V14 SQKNBD114.96). Briefly, 200fmol of linearized template was diluted in 12.5uL of water and supplemented with recommended volumes of buffer and ligase from the NEBNext® Ultra II End Repair / dA-tailing Module (NEB, E7546). Samples were mixed by pipetting and incubated at 20C for 5 minutes, followed by a 65C incubation for 5 minutes. Following end polishing, barcodes were ligated per manufacturer’s instructions, using the NEB Blunt/TA Ligase Master Mix (NEB, M0367). Samples were incubated at 25C for 20 minutes, before being quenched with EDTA and then purified over 0.4x Ampure beads. Native adapters were added, again per manufacturer’s protocol suing the NEBNext® Quick Ligation Module (NEB, E6056) before a second 0.4x Ampure bead cleanup using Long Fragment Buffer washes. Samples were eluted in elution buffer, and quantified using the Qubit system and the Qubit dsDNA HS Assay Kit (ThermoFisher, Q32851). 50fmol of final library was prepared following manufacturer’s instructions (lacking Bovine Serum Albumin) and loaded onto a R10.4.1 flow cell on a GridION Sequencer. Sequencing was conducted using the MinKNOW software on the super high accuracy setting.

Sequencing of the 1 nM ligand sort was repeated for greater sampling depth, with reads independently normalized by experiment.

#### DNA Library Evaluation by NGS

Both short-read Illumina next-generation sequencing and long-read Oxford Nanopore sequencing were performed to validate library assembly, including the originally designed and synthesized gene pools, samples following Accordion Cloning steps, and yeast display-transformed cells after transformation and positive sorting. Minimap2 (v2.31-r1302) was used to align both short and long reads against the appropriate reference sequences formatted to match the expected amplicon. The “map-ont” and “sr” presets were used for Minimap2 alignment of Oxford Nanopore and Illumina reads, respectively, with supplementary alignments discarded using SAMtools (SAM flag 2304, v1.21). Reads were then filtered: multimapping reads were discarded, and reads were counted only if they met the alignment identity (≥90%) and coverage (≥90%) thresholds. The formulas used were as follows:

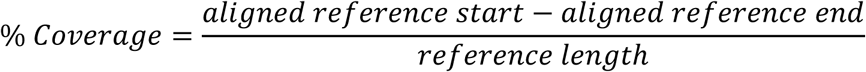

Counts were normalized to the total number of aligned reads that passed filtering and were then used to calculate enrichment of yeast binding relative matching yeast display-positive samples. Any reads that failed to align against a reference, multi-aligned, or failed the 90% identity and coverage cutoffs was classified as chimeric as these would suggest only partial coverage of the designed molecule.

### Yeast Display

The linearized plasmid containing the design library and bidirectional promoter fragment were transformed into *Saccharomyces cerevisiae* using electroporation to generate a yeast display library with α-agglutinin as the anchor protein. The transformed library was titrated and plated onto selective growth plates (C3260, Teknova) to quantify the library transformants. The library was cultured overnight at 30ᵒC in a SCD dextrose-containing selective media (1.47% sodium citrate, 0.429% citric acid monohydrate, 2% dextrose, 0.67% YNB, 0.14% Sigma Y2001 dropout supplement, 0.0076% leucine, and 0.0076% histidine). To display the Fab library on the yeast cell surface, the culture was subsequently induced at 20ᵒC for 40 hours in a galactose and raffinose-containing SCG media (0.54% Na₂HPO₄, 0.856% NaH₂PO₄·H₂O, 2% galactose, 2% raffinose, 0.67% YNB, 0.14% Sigma Y2001 dropout supplement, 0.0076% leucine, and 0.0076% histidine). Cells with successful surface display of the Fab library were detected and isolated using fluorescence activated cell sorting (FACS) with a Dylight-650 conjugated anti-human IgG F(ab’)2 secondary antibody (Cat #31132, ThermoFisher). For enrichment of target binding, 0.1nM of a 6XHis-tagged antigen was incubated with the induced library for 1 hour. Cells with bound antigen were detected with a PE-conjugated anti-His antibody (130-120-787, Miltenyi Biotec), washed with FACS buffer (PBS + 0.5% BSA) and sorted on a BD FACSAria™ Fusion cell sorter.

Target binding of the enriched cell populations were assayed using flow cytometry. Induced yeast cells were incubated with 0 nM, 0.02 nM, 0.1 nM or 0.5 nM of antigen for 1 hour followed by an incubation with anti-His-PE and anti-human IgG F(ab’)2 secondary antibodies. Cells were washed in FACS buffer and PE and Dylight 650 signals were measured on a BDFACSymphony™ flow cytometer.

### Ranking and selection of enriched designs from Yeast Display

Enrichment analysis was conducted for each design in the Yeast display experiment by comparing the normalized counts of each design in each binding sample (1 nM ligand, 1 nM ligand repeat with deeper read depth, and 0.1 nM ligand) relative to the normalized counts in the display-positive fraction. A pseudocount of 0.5 was added to each count to avoid divide-by-zero artifacts.

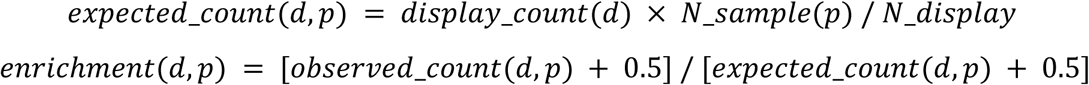

Counting error estimates were conservatively modelled by inspection of the 40 replicate alternate-codon variants of the parental control design. Using this conservative error estimate, we calculated a pseudo-Z-score of enrichment for each design in each fraction.

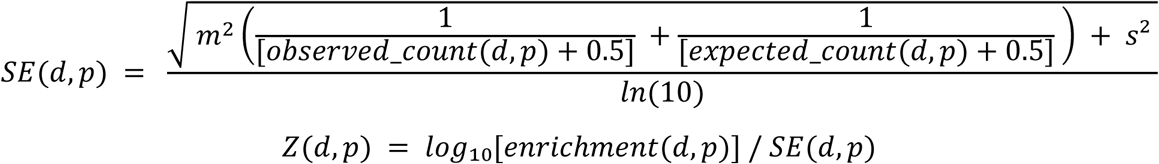

Where m=4.0 and s= 0.5. Designs which exceeded the parental pseudo-Z-score for the highest-signal parental control in the 1 nM ligand condition were deemed to show significant evidence of enrichment in that condition, while those which exceeded the negative Z-score for the parent in 0.1 nM condition were considered evidence of enrichment exceeding the parental depletion in this condition. In both cases, designs were ranked by Z-score to enable selection of the designs with highest quality evidence for binding and enrichment on yeast, to proceed to single-clone analysis.

The highest-scoring 106 sequences from the initial 1 nM sort, 238 sequences from the repeat 1 nM sort, and 230 sequences from the 0.1 nM sort were selected, collapsed on unique protein sequence, and an additional 38 unique highest-ranked designs from the repeat 1 nM dataset were brought forward, to comprise the 380 -member set of designs forwarded to single-clone analysis of affinity and developability characteristics.

### Cloning

The 384 candidates for biophysical characterization were individually cloned using standard Golden Gate methods. DNA sequences for individual molecules were obtained through a combination of commercial Gblocks (Twist Bioscience) and pre-existing sequences held in vectors. These were assembled into a final product using the NEBridge Golden Gate Assembly Kit (BsmBI-v2) (NEB, E1602L) according to manufacturer’s protocol and cycled between 42 C and 16 C for 30 steps at 1 min per step, followed by 5 min at 60 C. 2µL of the Golden Gate product was transformed into 5 µL of DH10B cells (NEB C3019P) using standard manufacturer’s protocol and plated. Colonies were picked and miniprepped using QIAprep 96 Plus kit (Qiagen 27291) and a VIAFLOW (Integra Biosciences). Purified plasmid DNA was subjected to paired-end short-read NGS library prep using the KAPA HyperPlus Kit (Roche, KR1145 – v5.19) according to manufacturer’s instructions. Libraries were sequenced using 2×150nt setting on Illumina’s iSEQ platform to a minimum depth of 100x. Variant calling was performed to verify that the constructs matched the expected designed sequences. To perform variant calling, bwa (bwa mem v1.16.1) was utilized to align NGS reads against reference followed by somatic variant calling performed by GATK Mutect2 (v4.2.5.0). In order to avoid spurious mutation calls, only variants with a minimum depth of 100x and allele frequency of 5% were considered. Clonal matches to reference were considered only when no variant was detected across the expected DNA construct.

### Expression

Recombinant proteins were produced using a proprietary stable glutamine synthetase knockout (GS-KO) Chinese hamster ovary (CHO) expression system and proprietary growth, selection, production, and feed media. For each transfection, 4 µg total plasmid DNA and 10 µL Lipofectamine LTX were separately diluted in Opti-MEM and combined. The DNA–reagent complexes were incubated at room temperature for 15–20 min, then mixed with 4 × 10⁶ viable cells suspended in 1 mL Opti-MEM in a 24-well deep-well plate. Cultures were incubated at 36°C, 5% CO₂, and 85% relative humidity with shaking. After 5–6 h, 2 mL growth medium was added to each well.

At 3 days post-transfection, cells were transferred to selection medium containing 12.5 µM methionine sulfoximine (MSX). Cultures were passaged in selection medium until recovery, then inoculated into proprietary production medium at 0.8–1.0 × 10⁶ cells/mL. Production cultures were maintained as a 10-day fed-batch and supplemented with proprietary feed medium at defined intervals. Cultures were harvested on day 10 of production, clarified by centrifugation, and filtered through a 0.22-µm filter.

### Purification

#### Small-scale purification of antibodies

Monoclonal antibodies (mAbs) were purified in a high-throughput, plate-based workflow. For each sample, 150 µL of Protein A MagBeads (GenScript, cat. no. L00273) was processed in a 24-well deep-well plate using a KingFisher Flex magnetic particle processor (Thermo Fisher Scientific). The beads were washed two times with 500 µL of Dulbecco’s phosphate-buffered saline without calcium or magnesium (DPBS; Sigma-Aldrich, cat. no. D8537), and bound antibodies were eluted with 450 µL of 100 mM sodium acetate, pH 3.6. Each eluate was neutralized with 1.5% (v/v) of 3 M Tris base, pH 10.95, dispensed using a MANTIS liquid dispenser (FORMULATRIX).

Samples from four 24-well plates were reformatted into a single 96-well plate using a Hamilton Vantage 2.0 liquid handler. Samples were transferred to an AcroPrep Advance 96-well filter plate with a 0.2 µm polyethersulfone membrane (Pall, Cytiva) placed above a Fisherbrand 96-well polypropylene deep-well collection plate (cat. no. 12-566-611). The plate assembly was centrifuged at 2,000 × g for 10 min, and the filtrates were collected in the underlying plate.

Protein concentrations in the filtrates were determined by measuring absorbance at 280 nm (A₂₈₀) using a Big Lunatic instrument (Unchained Labs). Purified mAbs were buffer-exchanged into formulation buffer containing 10 mM sodium acetate and 9% sucrose (w/v), pH 5.2, using a Big Tuna automated system (Unchained Labs) equipped with a 10 kDa molecular-weight-cutoff ultrafiltration membrane.

#### Scale-up purification of antibodies

Monoclonal antibodies (mAbs) were purified using a two-step chromatographic process consisting of Protein A affinity chromatography (ProA) followed by cation-exchange chromatography (CEX). Protein A capture was performed using MabSelect SuRe resin (Cytiva), with Tris-buffered saline (TBS) as the equilibration and wash buffer. Bound antibodies were eluted with 100 mM sodium acetate (NaOAc), pH 3.6, and the eluate was subjected to in-line dilution with 50 mM NaOAc, pH 5.5, prior to CEX purification. CEX was performed using Capto SP ImpRes resin (Cytiva), equilibrated with 50 mM NaOAc, pH 5.0. Bound antibodies were eluted using a linear gradient from 0% to 40% Buffer B (50 mM NaOAc, 1 M NaCl, pH 5.0) over 40 column volumes (CV), corresponding to a NaCl gradient of 0–400 mM.

CEX fractions were evaluated by analytical size-exclusion chromatography (aSEC) and microcapillary electrophoresis (MCE), and fractions were selectively pooled to achieve ≥95% purity. The pooled material was dialyzed against formulation buffer (10 mM sodium acetate, 9% sucrose, pH 5.2) using Slide-A-Lyzer dialysis cassettes with a 10 kDa molecular weight cutoff (MWCO; Thermo Scientific), followed by concentration using Pierce centrifugal concentrators (10 kDa MWCO). The concentrated material was filtered through a 0.2 µm cellulose acetate membrane, and protein concentration was determined by UV absorbance at 280 nm.

Final product purity was assessed using a LabChip GXII system under reducing (32.7 mM reducing agent) and non-reducing (25 mM iodoacetamide) conditions. Monomer content and high-molecular-weight species were evaluated by aSEC using a Zenix-C SEC-300 column (Sepax Technologies), with isocratic elution in 100 mM sodium phosphate, 250 mM NaCl, pH 6.8, over 10 minutes. Molecular identity was further confirmed by intact mass spectrometry through comparison of experimentally determined molecular masses with the corresponding theoretical masses.

### Analytics

#### Reversed phase liquid chromatographic mass spectrometric (RPLC-MS) and spectral processing

RPLC-MS data was acquired on an Agilent 6230B TOF LC/MS system with a 1290II Infinity UHPLC system. Chromatographic separation was achieved using a Zorbax SB300-C8 3.5 µm 2.1 x 50 mm column operated at a temperature of 70 °C. The solvents used were as follows: mobile phase A was water containing 0.1% v/v TFA; mobile phase B was 90% *n*-propanol containing 0.1% v/v TFA. Initial gradients conditions were 20% mobile phase B from 0.0 to 1.0 minutes; 1.0 to 9.0 minutes, 20-70% mobile phase B; 9.0-10.0 minutes, 70-100% mobile phase B, where it remains at 100% for 1 further minute. The flow rate was 0.5 mL/min. Approximately 10 µg of each molecule was loaded on to the RPLC-MS system for each analysis. Data was acquired over the *m/z* range 1000-7000. The source fragmentor, skimmer and octapole 1 RF values were: 470 V, 80 V and 800 V (peak-to-peak) respectively. The ESI capillary voltage was 5.9 kV. Gas temperature was 340 °C. Drying gas was 13 L/min. Nebulizer was 25 psig. Oa-ToF calibration was performed using the Agilent Tune Mix using the automated calibration procedure implemented through MassHunter Data Acquisition version B.06.01, Build 6.01.6157. All deconvolution was performed in Genedata Expressionist (2026.1).

#### Binding measurement

Binding of antibodies to antigen was tested using Surface Plasmon Resonance (SPR) technology on a Biacore 8K+ instrument (Cytiva). 10 nM of mAbs diluted in sample buffer (PBS plus 0.1 mg/ml BSA, 0.005% P20) were captured on the second flow cells of the eight channels of a Series S Sensor Chip Protein A, with the first flow cells used as the background control. Recombinant human antigen diluted in the same sample buffer, in the concentration ranged from 1.2 nM to 100 nM, was injected over the captured mAb surfaces in the Single Cycle Kinetic mode, for 120 seconds association, and 600 seconds dissociation at flow rate of 30 ul/min. PBS plus 0.005% P20 was used as running buffer. At the end of each cycle, the surfaces were regenerated by injecting 10 mM glycine, pH 1.5 for 30 seconds at 30 ul/min to remove captured mAbs. Binding data were analyzed using Biacore Insight Evaluation Software 6.0 (Cytiva). All the data were double referenced by subtracting the blank control surface (flow cell 1) and the blank cycle which injecting sample buffer only. Association rate constant (ka), dissociation rate constant (kd), equilibrium dissociation constant (KD) and maximum binding response (Rmax) were calculated from global fitting of the sensorgrams using 1:1 kinetic binding model provided in the Evaluation Software.

#### Size-exclusion analysis

Purified antibodies were analyzed by size-exclusion chromatography (SEC) to measure high-molecular-weight (HMW) species using a Thermo Scientific Vanquish UHPLC system with UV detection and a Zenix-C SEC-300 column (Sepax Technologies; 300 Å, 3 µm, 4.6 × 300 mm). Isocratic elution was performed with 100 mM sodium phosphate and 250 mM sodium chloride, pH 6.8, at a flow rate of 0.45 mL/min. Approximately 10–15 µg of each sample was injected, and absorbance was monitored at 214 nm. HMW content was reported as the summed area of early-eluting peaks assigned to HMW species, expressed as a percentage of the total integrated peak area.

#### Accelerated thermal incubation

Formulated protein samples (∼140 mg/mL in A52SuT buffer, 10 mM sodium acetate, 9% sucrose, 0.01% PS-80, pH 5.2) were aliquoted (∼70 µL per well) into 96-well plates (HSP9601; Bio-Rad Laboratories). A matched aliquot was analyzed at the initial time point (T0), while the plates assigned to thermal stress were incubated at 40°C for 2 weeks. After incubation, samples were analyzed by SE-UPLC to quantify HMW species as described above. These samples are designated 2 week 40°C (2wk40C).

#### Selection of molecules for high concentration formulation

Selection of candidates for scale-up was guided by a proprietary viscosity prediction model ^15^. Confidences were modestly differentiated, ranging evenly from a 42% to 62% chance of high viscosity. Designs were selected using Pareto-front analysis to identify variants with low or high predicted viscosity that were also Pareto-optimal for key biophysical characteristics, including binding affinity and purification quality. Two Pareto-front distributions yielded 43 sequences, which were down-selected to 21 by prioritizing lower K_d_ values and then the minimum sequence identity to a molecule with higher K_d_.

#### Viscosity measurement

Viscosity was measured at 25°C using a TA Instruments AR-G2 rheometer with a cone-and-plate geometry (20 mm diameter, 1.988° cone) and steel Peltier plate. Final sample concentrations ranged from 138 to 147 mg/mL in A52SuT buffer (10 mM sodium acetate, 9% sucrose, 0.01% PS-80, pH 5.2). Approximately 80 µL was loaded onto the plate and equilibrated for 30 seconds. A shear-rate sweep from 100 to 1,000 s⁻¹ was performed with three points per decade and a 25 s averaging time per point. Viscosity at 1,000 s⁻¹ was recorded in cP. Three independent assays were conducted.

#### Functional activity assay

Functional activity of the mAbs was evaluated by testing ability to antagonize their target receptor in a cell-based assay. HEK 293T cells stably expressing the target receptor were dissociated from culture flasks using Cell Dissociation Solution (Sigma S-014-C) and plated at 5,000 cells/well into 384-well plates in DMEM assay media supplemented with 0.1% BSA. The antibody molecules were titrated 4-fold covering a µM to sub-nM concentration range, plated in triplicate with the cells, and pre-incubated at 5% CO_2_, 37°C for 30 minutes. The stimulatory ligand was added at a final concentration equivalent to its EC90, in the presence of 0.5 mM IBMX, and incubated at 5% CO2, 37°C for 15 minutes. Following incubation, cyclic AMP (cAMP) production by the cells was measured using LANCE Ultra cAMP Detection Kit (Revvity TRF0263) following the manufacturer’s protocol. The cAMP TR-FRET signal was obtained by measuring the wavelengths at 665 nm and 615 nm using the EnVision Multimode Plate Reader (Revvity) and calculating the 665/615 signal ratio. Antagonist mAbs against this receptor block the stimulatory ligand from binding, causing a dose-dependent decrease in cAMP production by the cells. Using this kit, level of cAMP produced is inversely proportional to the quantified TR-FRET signal. Dose-response curves were generated by plotting the mAb concentration against the average of triplicate TR-FRET values, then fit using a log(agonist) versus response, variable slope (4 parameters) analysis using GraphPad Prism software (version 10.5.0).

**Supplementary Table 3.**
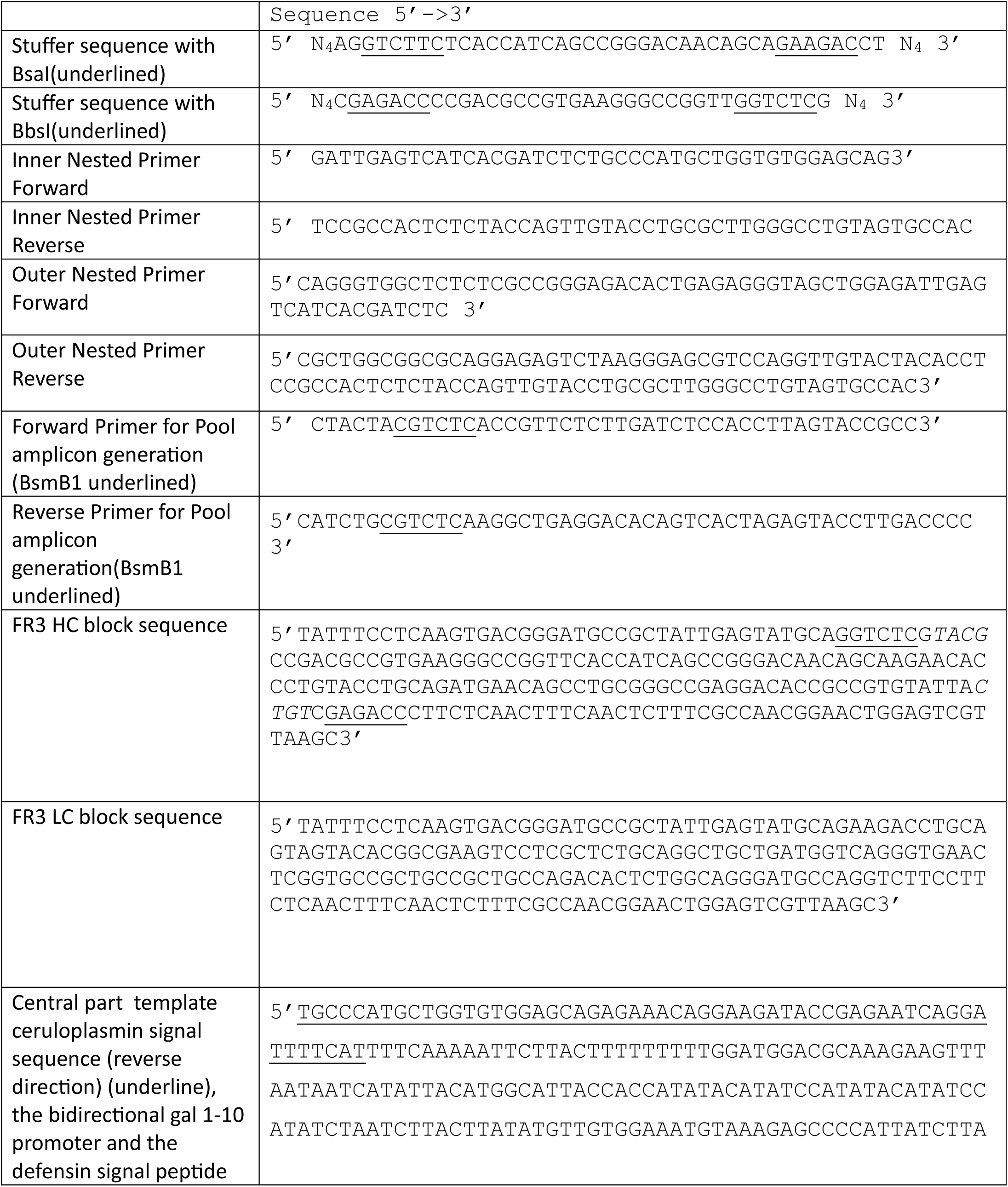
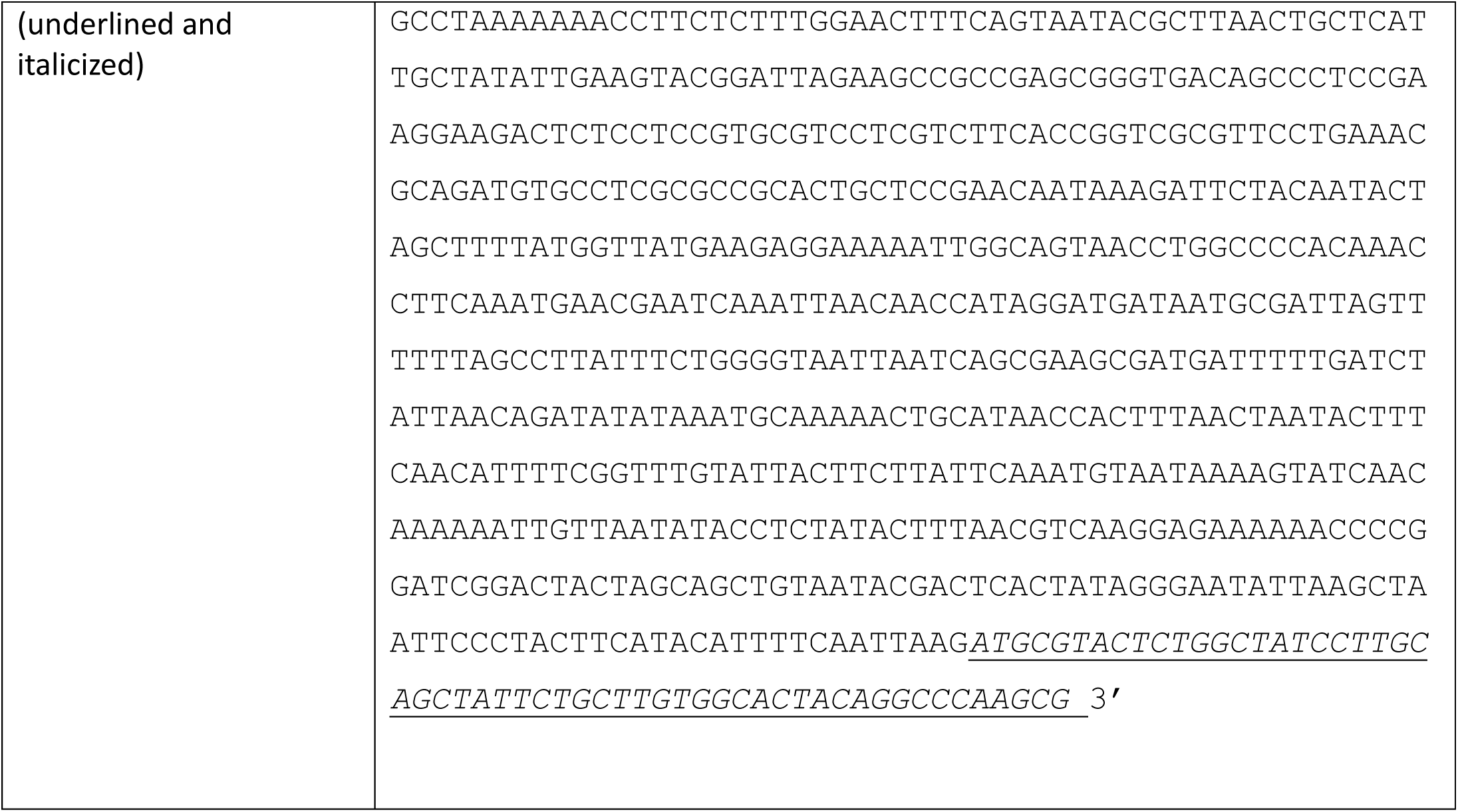
Reference Sequences for Accordion Cloning.

